# Contingency, parallelism, and polygenic adaptation underlie insecticide resistance in laboratory *Drosophila* populations

**DOI:** 10.64898/2026.12.08.772266

**Authors:** Leah J. Darwin, Camille P. Brown, Faye A. Lemieux, Rebecca Z. Bachtel, Yevgeniy Raynes, David M. Rand

## Abstract

Adaptive evolution fundamentally depends on the genetic architecture of the trait under selection and the genetic variation available within a population. Accordingly, our understanding of the genetic basis of adaptation now spans a wide spectrum, from selective sweeps at a few independent loci to coordinated polygenic shifts across many. How this process unfolds across recently diverged populations is complicated by their unique demographic histories that form the genetic landscape from which evolution proceeds. Here, we use experimental evolution of increasingly divergent replicate populations of *Drosophila* to characterize the role of historical contingency in polygenic adaptation. Twelve pairs of large experimental populations, which shared a defined history of population splitting, were exposed to either control or insecticide selection and whole-genome sequenced at intermediate time points over 60 generations of evolution. We show that partial selective sweeps were the dominant mode of evolution and were contingent on a population’s history, though many additional sweeps were parallel across diverged populations. Additionally, associated changes in gene expression implicated several paralogous detoxification genes in the evolution of insecticide resistance. Our results highlight how functional redundancy among genes and differences in standing variation create opportunity for historical contingency. This work more broadly contributes to our understanding of the genetic response to directional selection across closely related, but divergent populations and the factors that contribute to differences in their adaptive outcome.

## Introduction

The unique genetic architecture of a complex trait shapes its evolutionary dynamics as a population adapts to a new environment. Genome-wide association studies have revolutionized the way we think about complex traits, revealing that many are highly polygenic [1, 2]. This observation complicates classical population genetics models of adaptation, which have historically focused on the dynamics at a single locus [3]. While these models provide mathematically tractable descriptions of how a novel beneficial allele sweeps through a population, they do not readily extend to the joint dynamics of the many loci contributing to a complex trait. Under the framework of polygenic adaptation, small, coordinated shifts in allele frequencies collectively change the trait’s population mean [4]. More recent theoretical work has sought to reconcile these two models by proposing that selective sweeps and polygenic adaptation are not mutually exclusive but rather endpoints on a continuum [5–8]. When many loci contribute to adaptation, the evolutionary trajectory a population follows depends on the genetic landscape shaped by its demographic history. Processes such as population splits, admixture, and drift determine which alleles are present and at what frequencies, and may present multiple accessible paths to a new phenotypic optimum. Despite this recent shift in focus from selection on independent loci underlying a trait to the dynamics of polygenic adaptation, little attention has been paid to how repeatable this process may be across populations with distinct demographic histories.

A major open question is whether polygenic traits evolve in parallel across recently diverged populations, or if their evolutionary trajectories are instead shaped by historical contingency. Parallelism may be expected among recently diverged populations because they share much of their genetic variation, making it more likely that their adaptive responses will be similar [9]. The extent of this parallelism is determined by the source of adaptive genetic variation and the degree of redundancy in the genotype-phenotype map. Selection on beneficial alleles shared as standing variation among related populations is expected to produce greater parallelism than selection on *de novo* mutations, which arise independently in each population and are therefore less likely to affect the same genes [9–11]. In contrast, redundancy in the genotype-phenotype map can reduce parallelism: a highly redundant map increases the number of available adaptive solutions in genetically similar populations, resulting in divergence [11, 12]. While recently diverged populations share a considerable amount of genetic variation, even very young splits can generate distinct genetic landscapes from which evolution proceeds. Evolutionary outcomes that depend on a population’s history exhibit “historical contingency” [13]. For example, each population’s unique history of admixture can generate distinct patterns of linkage disequilibrium, including long haplotypes that can hinder or promote changes in allele frequencies [14, 15]. Understanding which features of genetic variation, architecture, and demography determine whether populations adapt in parallel or follow historically contingent trajectories is critical to explaining how complex traits evolve across the many related populations that comprise a species.

Experimental evolution of laboratory populations can provide direct insight into the genetic dynamics of adaptation and the extent of parallelism, overcoming many of the significant challenges posed by studies of natural populations. Unlike in natural populations, the demographic history, selective pressure, and timing of selection can be controlled in experimental populations. Evolve and resequence (E&R) approaches combine experimental evolution with whole-genome sequencing to track coordinated allele frequency changes associated with polygenic adaptation through time. This type of time series data is often very difficult to procure from natural populations of interest, especially if generation times are long. E&R studies have found extensive evidence for polygenic adaptation in fruit flies [12, 16–19], yeast [20, 21], copepods [22, 23], and nematodes [24], offering some of the clearest empirical support for this mode of evolution. In these studies, changes in allele frequencies range from small, coordinated shifts across the entire genome [17] to more concentrated sweep-like signatures at individual loci [25–27]. Additionally, the ability to replicate populations powers both the detection of signatures of selection and the measurement of parallelism across populations. E&R studies with replicate populations exposed to the same selective regimes have reported evidence for both parallel [10, 28–30] and divergent [12, 31–33] adaptation. The E&R experimental framework, therefore, enables a direct study of the continuum of models of genetic adaptation and the factors that determine the repeatability of adaptation across populations.

Insecticide resistance is a compelling paradigm to study adaptation of complex traits using the E&R framework as it is one of the most well-documented examples of rapid adaptation in both natural and laboratory populations. Previous studies have revealed a range of genetic responses to insecticide selection including hard selective sweeps from single-origin mutations [34, 35], partial selective sweeps [36, 37], soft sweeps from standing variation [38, 39], and multigenic GWAS signals [40]. Variation in the genetic basis of resistance to different insecticides may be explained in part through some combination of the availability of beneficial mutations, the effect sizes of those mutations, and the degree of selection intensity [41, 42]. These studies consistently observe that the genetic targets of selection are relatively limited and fall into two major classes of genes: genes encoding the molecular target of the insecticide (“target-site” genes) and major metabolic resistance genes [42]. With a narrow selective target and limited redundancy among commonly implicated gene families [43], insecticide evolution may have a relatively parallel genetic basis across populations, providing an opportunity to study the complex genetic dynamics of polygenic adaptation.

Here, we used 24 phylogenetically structured experimental populations of *Drosophila melanogaster* evolving under insecticide selection to investigate the repeatability of adaptation and the role of historical contingency. We successively split populations over 20 generations of experimental evolution in a control laboratory environment to generate related populations with unique histories. For over 40 subsequent generations, half of the populations were subjected to selection using a sublethal dose of the insecticide rotenone, a naturally occurring mitochondrial Complex I inhibitor [44]. We observed convergent phenotypic evolution of rotenone resistance across all exposed population lineages. Using longitudinal pooled sequencing of all 24 populations, we found that adaptation to rotenone is polygenic, involving loci that exhibit sweep-like signatures. Across the implicated loci, we found evidence for both historical contingency and parallelism. Our results demonstrate that the evolution of polygenic traits can be sensitive to population history among even very closely related populations.

## Results

### Independent populations converge on a dominant resistance phenotype despite initial genetic divergence

We investigated the role of historical contingency in the adaptation to rotenone across 24 independently evolving *D. melanogaster* populations. A single base population was established by intermixing 44 mitonuclear hybrid *D. melanogaster* lines chosen to provide substantial standing genetic variation in both the nuclear and mitochondrial genomes. During a 20-generation preselection period under control laboratory conditions, sequential population splits generated a set of replicate populations with shared ancestry but distinct evolutionary histories (Figure 1a). The first split of the base population at generation F2 defined two descendant population histories, which we refer to as Population Histories 1 and 2. After the preselection period, six populations within each history were exposed to rotenone selection. Each population exposed to rotenone selection (hereafter, rotenone-evolved) was paired with an independently evolving control population (hereafter, control-evolved) that shared a nearly identical genetic starting point (Figure 1a).

**Figure 1:**
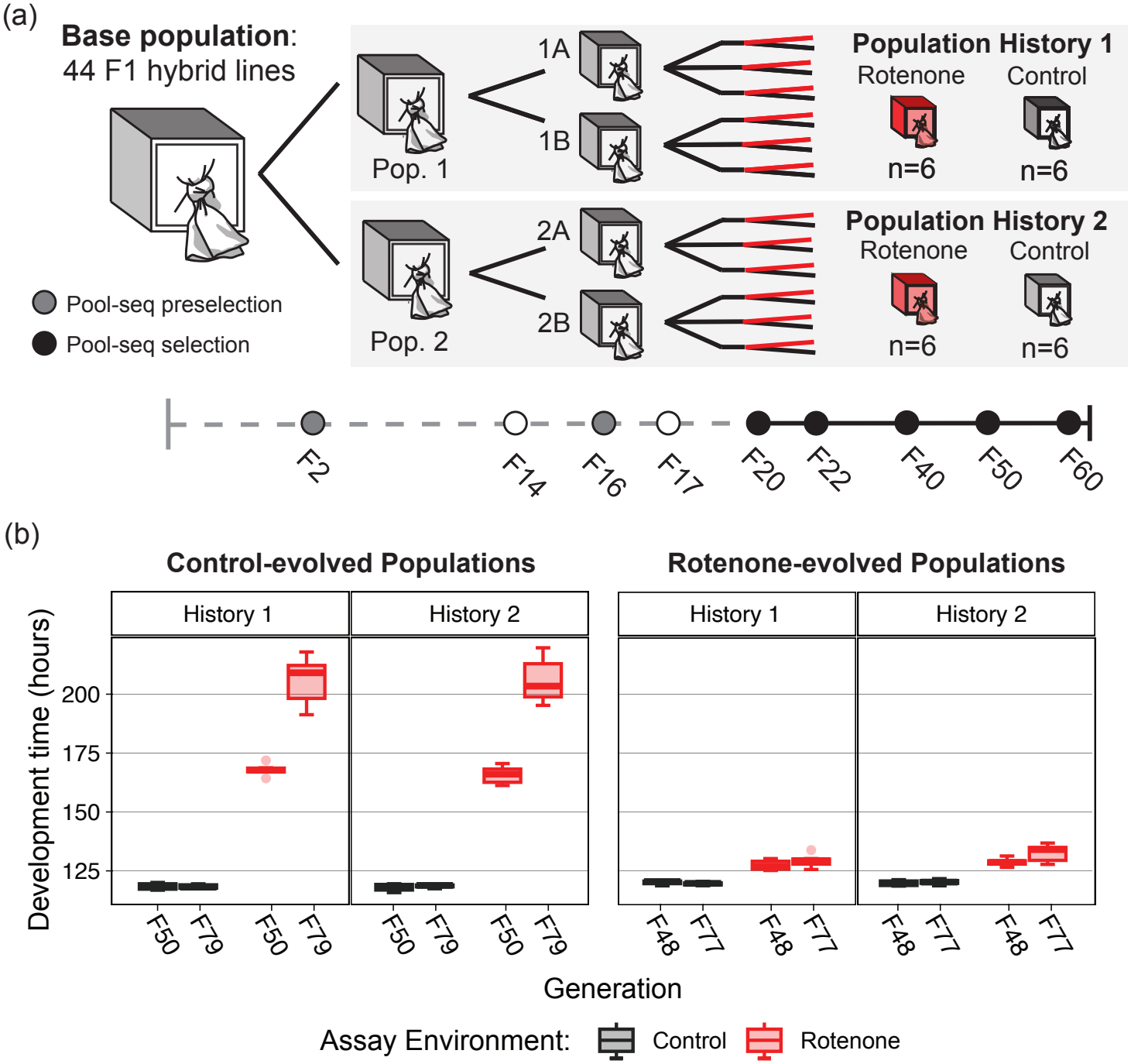
Experimental evolution of rotenone resistance. **(a)** Females from 44 F1 genotypes were pooled into the base population that was then sequentially split during the preselection period (F0-F20). The early split at generation F2 defined two independently evolving population histories (Pop. 1, Pop. 2). Another split at generation F14 created descendants of the two population histories (1A, 1B, 2A, and 2B). At the start of the rotenone selection experiment (F20), 6 pairs of control and treatment populations were initiated for each population history generated by population-splitting events (1A1–1A3, 1B1–1B3, 2A1–2A3, 2B1–2B3). Pooled-sequencing of 200 males was performed for all populations in both the preselection and selection periods. Solid dots show generations where pool-seq was performed: grey dots mark the preselection generations, and black dots mark generations sampled for the response to selection. Open dots correspond to population expansion events that were not sequenced. **(b)** Development time for control-evolved (n=12) and rotenone-evolved (n=12) populations across two time points on control and rotenone assay environments. The left panel shows that exposure to the rotenone assay environment increased development time for control-evolved populations from both population histories 1 and 2. The right panel shows the resistance phenotype where exposure to the rotenone assay environment no longer drastically increases development time of rotenone-evolved populations from histories 1 and 2.

To quantify genetic differences between populations preceding selection, we performed pooled-sequencing at two generations following population splits and estimated allele frequencies (6 pools; solid grey colored dots identify sampled generations in Figure 1a). Then, we compared genome-wide differences in allele frequencies between populations using pairwise *F_ST_* and hierarchial *F*-statistics. At generation F2, immediately following the first population split, *F_ST_* was 0.016 between Pop. 1 and Pop. 2 (Figure 1a, Figure S1). Pairwise *F_ST_* comparisons between descendants of these two populations were between 0.014 and 0.019 (Figure S1). We additionally compared *F*-statistic values for two groups at generation F20, defined as descendants of Pop. 1 or Pop. 2 at the F2 split (Figure 1a). Hierarchical *F*-statistics partition differentiation into the component among populations within a group (*F_SG_*) and the component between groups (*F_GT_*), relative to the total (*F_ST_*). We found that the component of differentiation between the two groups of populations descended from the F2 split was small (*F_GT_* = 0.0035, Table S1) compared to the differentiation within groups (*F_SG_* = 0.012, Table S1). Differentiation between the groups defined by the F14 split was smaller still than between the groups defined by the F2 split, both among descendants of Pop. 1 (1A vs. 1B: *F_SG_* = 0.012, *F_GT_* = 0.0008, Table S1) and descendants of Pop. 2 (2A vs. 2B: *F_SG_* = 0.011, *F_GT_* = 0.0014, Table S1). These findings suggest that, prior to selection, populations retained a small but detectable signature of shared ancestry (*F_GT_* jackknife confidence intervals excluded zero, Table S1) and accumulated larger population-specific differentiation.

After more than 35 generations of selection, we tested whether the rotenone-evolved populations had acquired resistance to rotenone relative to their paired control-evolved populations. To assess a population’s sensitivity to rotenone, we quantified rotenone-induced delay in development time, a well-characterized trait associated with rotenone toxicity [45, 46]. Development time was measured as the time from egg to pupa in density-controlled samples of individuals from all 24 populations on control and rotenone assay environments and was repeated across two time points. The control-evolved populations had an average development time of 118.3 hours on the control assay environment (Table S2, Figure 1b). Exposure to rotenone delayed development by ~68 hours, increasing the average development time to 186.3 hours (Table S2, Figure 1b). All 12 rotenone-evolved populations gained incomplete but substantial rotenone resistance. The average development time of rotenone-evolved populations on the rotenone assay was 129.6 hours, 56.8 hours faster than that of the control-evolved populations (Table S2, Figure 1b). Rotenone-evolved populations developed in an average of 119.9 hours on the control assay environment. Overlapping confidence intervals between the control- and rotenone-evolved populations suggest that there is little to no trade-off for rotenone resistance (Table S2). Population history had no significant effect on development time (*p* = 0.715, Table S3). Development time differed significantly between the two time points we sampled (*p<* 0.0001), but this difference was not attributable to a change in the magnitude of rotenone resistance across time points (Table S4, Figure 1b). Together, these results demonstrate convergent phenotypic evolution of rotenone resistance across both population histories.

We next assessed the dominance of the resistance phenotype by measuring development time in heterozygote offspring. To do this, we performed reciprocal F1 crosses between virgin flies from five paired control/rotenone population lineages. Development time of the hybrid offspring was measured in both control and rotenone assay environments. We found that on the rotenone assay environment, offspring of both reciprocal crosses between resistant and sensitive populations had a significantly faster development time than the offspring of the sensitive×sensitive crosses (*p <* 0.0001, Figure S2, Tables S5, S6). Offspring from the cross between rotenone-evolved females and control males did not differ significantly from the offspring of the resistant×resistant cross on the rotenone assay environment (*p* = 0.0723, Table S6), suggesting that resistance was fully dominant. However, offspring from the reciprocal cross between control-evolved females and rotenone-evolved males developed, on average, 16.8 hours more slowly than the offspring of the resistant×resistant cross on the rotenone assay environment (*p* = 0.0002, Table S6). Crosses with rotenone-evolved females yielded offspring with faster development time than the offspring of the reciprocal cross on the control assay environment as well (difference of 17.39 hours, *p <* 0.0001, Table S6). These observed effects imply that parent-of-origin or sex-specific genetic factors (X-linked or mtDNA) modify the largely dominant evolved resistance effect.

### Rotenone resistance has a polygenic architecture

To quantify the genetic changes underlying adaptation to rotenone, we estimated population allele frequencies using pooled-sequencing of all populations at intermediate time points across the experiment (120 pools; solid black colored dots identify sampled generations in Figure 1a). Decomposition of genome-wide allele frequencies with PCA revealed that the majority of genomic differentiation occurred at later generations (F50–F60) and was shared across both control and rotenone selective environments, likely reflecting adaptation to the shared laboratory environment (Figure S3a,c). We also found differentiation in allele frequencies between selective environments and population histories (Figure S3a,b). Notably, more genome-wide variation was explained by population history than the shared response to the selective environment (Figure S3c). To further interrogate the genome-wide effect of history between control and rotenone populations, we calculated hierarchial *F*-statistics within selective environment at generation F60. Differentiation between history groups 1 and 2 was the greatest in the rotenone populations (*F_GT_* = 0.0139, Table S7), but smaller than differentiation within groups (*F_SG_*= 0.0455, Table S7). Group specific variation in the rotenone populations attributable to population splits at F14 was indistinguishable from zero (Table S7). The control populations had less variation both within history groups 1 and 2 (*F_SG_*= 0.0240, Table S7) and between groups (*F_GT_* = 0.0037, Table S7). These results indicate that the effects of history were more pronounced in populations experiencing selection, although, for both selective environments, the majority of variation was within groups.

SNPs under selection were identified using a *F*-test for the time-by-treatment interaction effect in a generalized linear model (GLM) (Equations 3–4, [47]). We found a total of 890 significant SNPs (Figure 2a), indicating a polygenic architecture for rotenone resistance. Significant SNPs were non-randomly distributed across the genome, clustering in physically adjacent regions, likely reflecting hitchhiking rather than independent associations. The GLM test we used did not account for non-independence among replicates sampled across multiple time points, so we additionally fit a generalized linear mixed model (GLMM) that accounted for these dependencies with random effects (Equations 5–6). We found that the reported significant SNPs are largely the same across both tests (620 overlapping sites, Figure S4b), and that the identified regions of allele frequency changes were large and consistent enough to be confidently associated with rotenone selection (Figure S4a). Taken together, these findings indicate that the response to rotenone was polygenic but the shared response was limited relative to the effects of general laboratory adaptation and population history.

**Figure 2:**
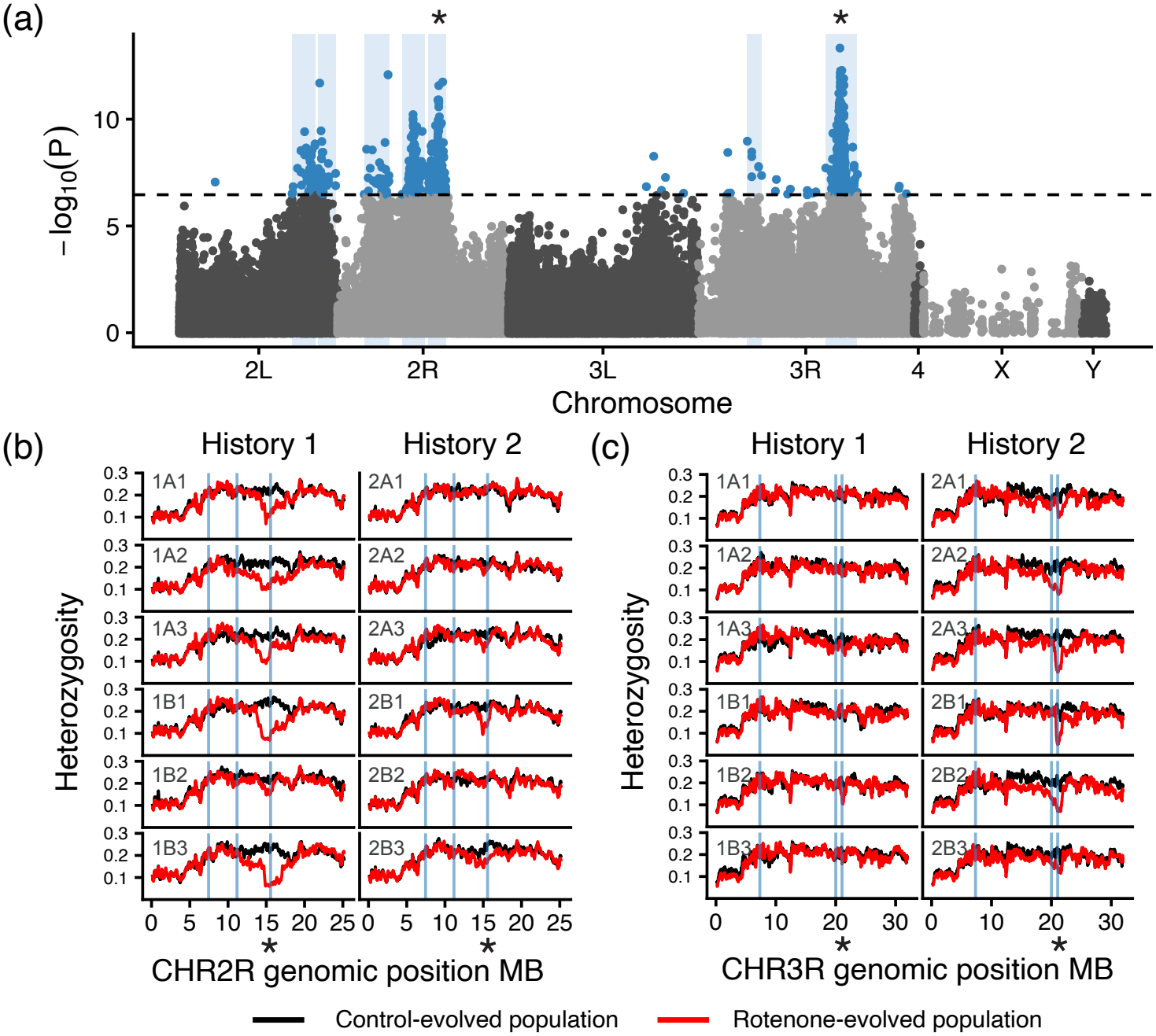
Genetic signatures of rotenone selection. **(a)** Manhattan plot of time-by-treatment interaction effect from the GLM model. Highlighted SNPs are significant at the Bonferroni correction threshold (dashed line). Highlighted regions reflect clustered regions of physically-adjacent, significant SNPs (*<*4 kb, *>*5 SNPs). Estimated heterozygosity at generation F60 in a genomic sliding window (200 kb width, 20 kb step) across **(b)** chromosome arm 2R and **(c)** chromosome arm 3R. Clustered SNP regions highlighted in panel (a) for chromosome arms 2R and 3R are shown as vertical blue lines in panels (b) and (c) to highlight the overlap between the two tests. Regions associated with a decrease in heterozygosity are indicated with an asterisk (*). Each sub-panel is a lineage pair of populations: control-evolved (black) and rotenone-evolved (red), with population IDs given in the top left corner. Populations from history 1 grouped in the first column and history 2 grouped in the second.

To test for classic sweep signatures of selection, we quantified heterozygosity in 200 kb sliding windows using allele frequency estimates from generation F60. Consistent with a strong selective sweep, heterozygosity on chromosome arm 2R was reduced to almost zero in five populations (1A1, 1A2, 1A3, 1B1, 1B3) while diversity was maintained in the paired control populations (Figure 2b). Notably, these five populations were all from population history 1 (6 total populations), supporting the role of historical contingency in adaptation to rotenone. Losses in heterozygosity aligned with the site on chromosome 2R with one of the regions identified through clustering physically-adjacent, significant SNPs (Figure 2b). At the same position, four additional populations (1B2, 2A3, 2B1, 2B3) showed a moderate decrease in heterozygosity compared to the control populations, consistent with an incomplete or soft selective sweep (Figure 2b, shown in greater detail in Figure S5). Chromosome arm 3R revealed a similar pattern, where heterozygosity was depressed to almost zero in four populations (2A2, 2A3, 2B1, 2B2) at a region where we identified changes in many physically-adjacent SNPs (Figure 2c). All four of these populations belonged to the second population history, further supporting a role for historical contingency. In an additional three populations (1B2, 2A1, 2B3), we observed less dramatic decreases in heterozygosity (Figure 2c, shown in greater detail in Figure S6). For other significant sites identified with the *F*-test, there were no associated deviations in heterozygosity between the control and rotenone populations (Figures S7–S6). Importantly, the selective sweep signatures that were observed were confined to distinct genomic regions that differed between population histories. These results provide strong evidence that selective sweeps were contingent on prior phylogenetic history.

### Evidence for multiple parallel evolutionary paths associated with population history

Next, we examined allele frequency changes (AFCs) for evidence of parallel evolution across replicate populations. To do so, we performed eigenanalysis on normalized AFC matrices (Equation 7, [48]). Regions in which most of the variation in AFCs is explained by a single dominant eigenvector indicate highly parallel evolution. Multiple dominant eigenvectors suggest that populations are evolving along several distinct but recurring axes, a pattern termed “multi-parallel” evolution [48]. In contrast, the absence of a dominant shared axis indicates largely divergent evolution. We applied this approach to chromosome arms on which we detected signals of selection with the GLM model *F*-test (2L, 2R, and 3R; Figure 2a) and used a permutation test to define an empirical null expectation [48]. We identified three regions associated with highly parallel evolution on chromosome arms 2L and 2R (Figure 3a). Another two regions showed evidence for multi-parallel evolution on chromosome arms 2R and 3R (Figure 3a). Linkage disequilibrium prevents the identification of causal SNPs within regions exhibiting parallel responses. Because founder chromosomes carry linked variants as intact haplotypes, we instead compared genetic similarity among populations by estimating the relative ancestry frequencies of the founder chromosomes used to initiate the base population. The composition of ancestral nuclear chromosomes included three North American backgrounds (OreR, *w*^1118^, and DGRP375), 10 backgrounds from Beijing (Bei), and 10 from Zimbabwe (Zim). In both 2L regions that showed evidence of parallel evolution (2L:16.72–20.12 Mb, 20.56–23.17 Mb), the rotenone populations exhibited parallel increases in the frequencies of the same three founder ancestries (OreR, DGRP375, and Bei38) across both histories (Figure S8). This suggests that these are likely a single region and span ~6.45 Mb. Similarly, the region on chromosome arm 2R (2R:9.55–12.91 Mb) showed a parallel increase in the OreR founder across both population histories (Figure S8). The multi-parallel response on chromosome arm 2R (2R:13.46–16.03 Mb) was associated with two alternative founder ancestries that differed between population histories: *w*^1118^ increased in parallel in Population History 1, and Bei42 increased in parallel in Population History 2 (Figure 3b). A similar but weaker pattern of association with population history was observed for the multi-parallel response on chromosome arm 3R (3R:20.57–23.65 Mb): Bei54 had a greater increase in Population History 1 and DGRP375 increased in both histories (Figure 3b). Interestingly, no single founder background reached fixation in any region (Figure 3b, Figure S8), consistent with incomplete soft sweeps that often involved multiple founder origins. Together, inference of founder ancestry in regions associated with selection showed evidence for both parallel responses across divergent population histories and responses specific to a particular history, providing additional evidence for historical contingency.

**Figure 3:**
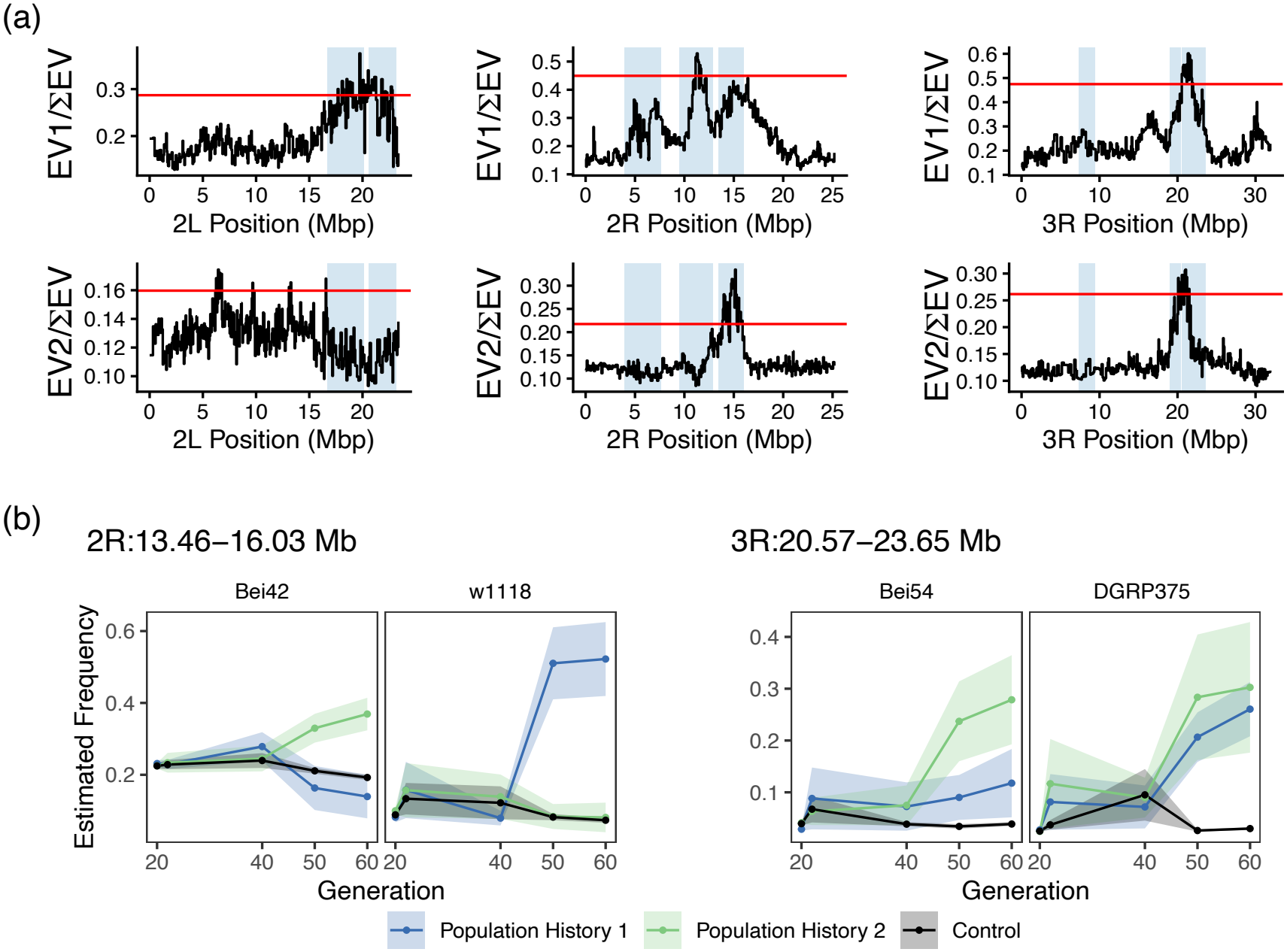
Parallel and history-associated genetic changes in response to selection. **(a)** SNP-based test of parallel genetic allele frequency changes. Eigenvalues for eigenvector 1 (EV1) over the summed eigenvalues (ΣEV) give the proportion of variance explained by the first eigenvector for allele frequency changes. Eigenvalues for eigenvector 2 (EV2) over the summed eigenvalues (ΣEV) give the proportion of variance explained by the second eigenvector for allele frequency changes. These proportions are shown in 500 SNP wide windows for chromosome arms 2L, 2R, and 3R. The red line shows the 99% significance threshold for parallelism/multi-parallelism from a permutation test. Significant EV1/ΣEV values may be interpreted as parallel responses and significant EV2/ΣEV values as multi-parallel. Shaded blue regions correspond to regions with SNPs detected to be under selection via the GLM/*F*-test (Figure 2a). **(b)** Line plots show founder background trajectories associated with significant multi-parallel (EV2/ΣEV) values in panel (a). For each region (genomic coordinates, larger titles), a subplot shows the frequency trajectories for a different founder background (inbred line names, smaller subplot titles). Founder trajectories shown correspond to backgrounds that increased in frequency in multiple rotenone-evolved populations. Estimates of each background are averaged across the replicate rotenone-evolved populations and are grouped into population histories. Control-evolved populations are shown in black and are averaged across histories. The shaded area around each line plot shows the replicate standard error.

### Contingent responses are partly explained by genetic differences present before selection

The evidence for historical contingency prompted us to ask whether the different adaptive paths could be predicted from genetic variation present at the onset of selection (generation F20). At F20, founder genotype frequencies did not differ between history groups in the sweep regions associated with history (Figure 3b). We therefore reasoned that other differences in genetic composition within these regions might explain the contingency, and that such regions would be outliers for the statistics that detected history-associated differences at F20: the between-group component of the hierarchical *F*-statistics (*F_GT_*, Table S1) or the separation of history groups in PC space (Figure S3). Neither of the two regions identified as having differences between the two population histories (2R:13.46–16.03 Mb and 3R:20.57–23.65 Mb, Figure 3b) had a mean *F_GT_* value above the genome-wide average (*F_GT_* = 0.0027, 0.0025 for 2R and 3R regions, respectively, Figure S9). Next, we used a local PCA approach that has been previously used to identify population structure in windows across the genome [49]. Briefly, PCA is performed in each genomic window, and multidimensional scaling (MDS) is then applied to the pairwise distances between the window-level PCA maps. Windows at the “corners” of the resulting MDS plot represent distinct patterns of population structure. Using this approach, we found that the region on chromosome arm 2R (2R:13.4–15.7 Mb) showed a signature consistent with population structure at generation F20 (Figure S10). These findings suggest that this particular region of the genome differentiated in its genetic composition prior to F20 and contributed to historically contingent responses to selection. The 3R region was not an outlier for *F_GT_* or in PC space. This suggests either that allele frequency differences between history groups were too small to detect, or that the observed contingency requires a more complex explanation, such as epistasis or haplotype structure.

### Mitochondrial DNA selective response

Given that rotenone targets mitochondrial Complex I, we tested if variation in the mitochondrial genome (mtDNA) contributed to adaptation to rotenone. Because Complex I is composed of protein subunits encoded by both the mitochondrial and nuclear genomes, rotenone target-sites under selection in both genomes are of particular interest as potential signatures of mitonuclear coadaptation. In the initial base population, we introduced 22 unique mitochondrial haplotypes, including two from different species, and estimated the frequencies of each haplotype using the pooled-sequencing data. Similar to the nuclear SNP-based tests, mtDNA haplotype frequencies exhibited a significant treatment-by-time interaction effect in a permutation-based ANOVA (*p* = 0.0042), indicating that the composition of mtDNA haplotypes has changed over time between selection regimes. PCoA revealed moderate separation between the control and rotenone populations at generations F50 and F60, similar to the nuclear genome (PCo2, Figure S11). However, no mtDNA haplotype consistently increased over time in multiple populations (Figure S12). In general, changes in mtDNA haplotype frequencies between control and rotenone populations were small (*<* 0.1) and inconsistent across populations and time points (Figure S12). At later generations, we observed a slight increase in frequency of *D. mel* mtDNAs originating from Beijing in the rotenone populations (Figure S12). Overall, there was limited evidence that mtDNA variation contributed meaningfully to the evolution of rotenone resistance and consequently, little support for a role of mitonuclear coadaptation as a significant factor in the adaptation to rotenone exposure.

### Transcriptional changes to detoxification and stress genes in evolved populations

To test if genomic responses were associated with parallel transcriptional changes, we performed RNA sequencing on three rotenone/control population pairs that were selected to represent the different sweep signatures we observed (1A3, 2A2, 2A3, Figure 2b–c). Individuals sampled from each population were exposed to both control and rotenone assay environments prior to sequencing. Transcriptome-wide variation in gene expression was primarily explained by the rotenone assay environment and the population’s selective history (Figure S13). Consistent with the strong effect of the assay environment, the induced transcriptional response to the rotenone assay environment was highly consistent across the control-evolved populations, sharing 5829 differentially expressed genes (Jaccard overlap *J* = 0.56, Table S8).

We next sought to identify transcriptional changes associated with adaptation to rotenone. Comparisons between the control-evolved populations on the control assay environment and the rotenone-evolved populations on the rotenone assay environment identified differentially expressed genes (DEGs) associated with an evolved transcriptional response induced by rotenone exposure. A total of 357 DEGs had an evolved response induced by rotenone, but only 21 DEGs were shared across all three population lineages (*J* = 0.059, Table S8). To test whether DEGs were non-randomly associated with regions showing allele frequency changes (Figure 2a), we used a permutation test for enrichment of DEGs in these regions relative to chance. In the 1A3 and 2A3 populations, a significantly greater proportion of DEGs fell within these regions than expected by chance (46 of 173 DEGs, *p* = 0.005, and 53 of 168 DEGs, *p <* 0.0001, respectively, Table S9). We performed similar comparisons between the control-evolved and rotenone-evolved populations on the control assay environment to identify parallel transcriptional changes associated with an evolved and constitutively expressed transcriptional response. We identified a total of 175 DEGs associated with an evolved and constitutively expressed response, 20 of which were shared across all three population lineages (*J* = 0.114, Table S8). As with the induced response, DEGs were significantly enriched within allele frequency change regions in both 1A3 (36 of 104 DEGs, *p <* 0.0001) and 2A3 (27 of 76 DEGs, *p* = 0.0005; Table S9). DEGs that overlapped with genomic regions associated with selection were considered strong candidates for transcriptional evolution. Among the candidate genes were several detoxification-related genes in the cytochrome P450 (*Cyp*) and UDP-glycosyltransferase (*Ugt*) families, as well as genes in the Bomanin (*Bom*) and Turandot (*Tot*) families, which have been implicated in host tolerance of toxic damage and stress in *Drosophila* [50] (Figure 4a). Notably, many of the cytochrome P450 genes were identified as DEGs in all three sequenced populations, suggesting parallel transcriptional evolution (Figure 4a). Because the RNA-seq experiment did not include a common garden step, some expression differences could reflect plasticity (including parental or developmental effects, as observed in F1 hybrids, Figure S2) rather than heritable change. However, the non-random overlap between DEGs and regions with allele frequency changes, in both the induced and constitutive comparisons, is difficult to explain by plasticity alone and suggests that at least a substantial subset of these expression differences have a genetic basis. These results provide a functional link between the parallel allele frequency changes observed during the experiment and genes associated with xenobiotic detoxification and stress tolerance.

**Figure 4:**
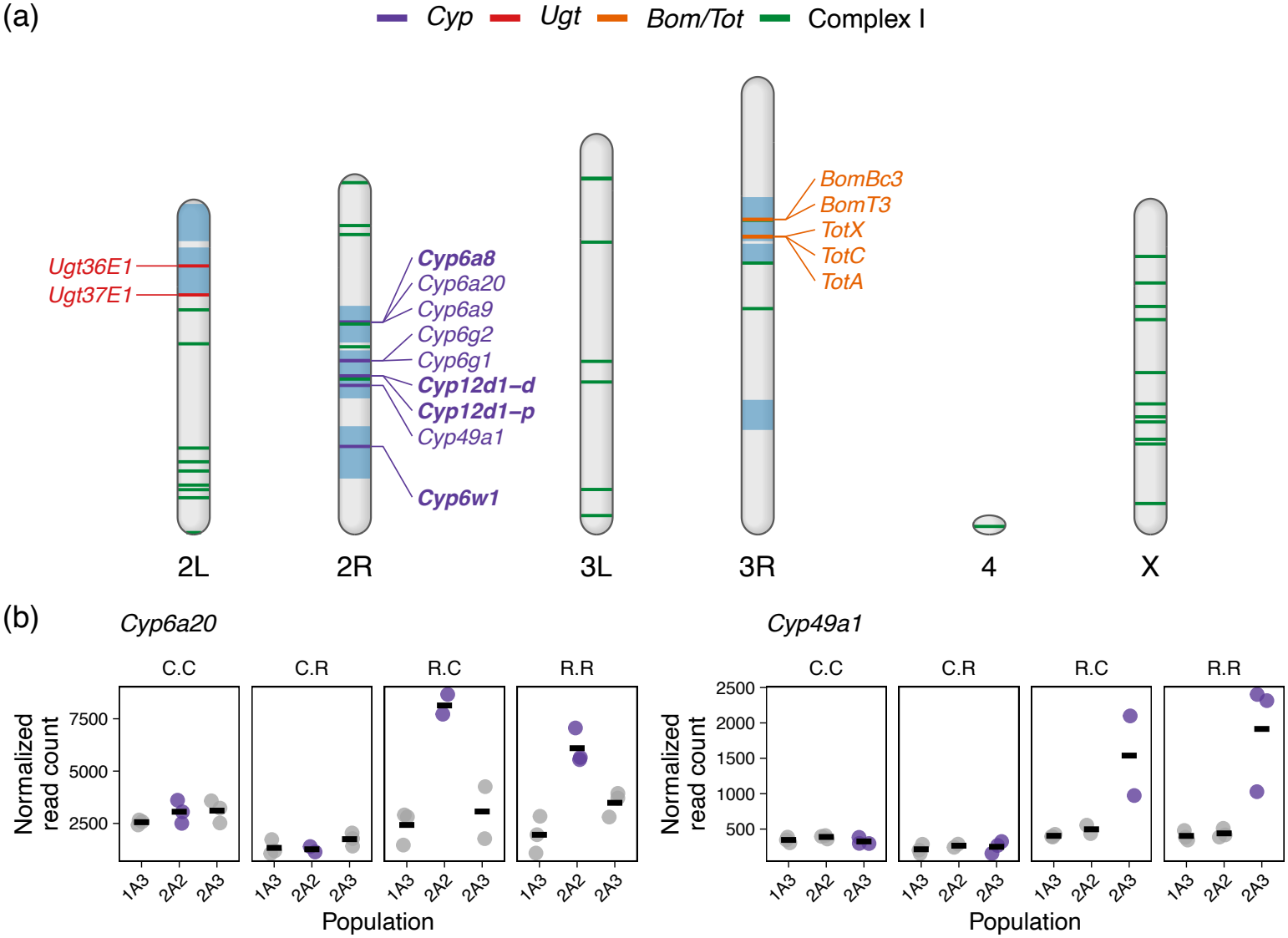
Shared and divergent gene expression responses to selection. **(a)** Chromosome map showing overlap between regions with SNPs detected to be under selection via the GLM/*F*-test (Figure 2a) and significantly differentially expressed genes. Only genes from families with potentially relevant function are shown: cytochrome P450 (*Cyp*) involved in insecticide detoxification, UDP-glycosyltransferase (*Ugt*) involved in the conjugation and excretion of xenobiotics, and the Bomanin/Turandot (*Bom/Tot*) families grouped due to their shared involvement in host tolerance of toxic damage and stress. Nuclear-encoded mitochondrial Complex I genes are also shown because they are targeted by rotenone. Differentially expressed genes that fall into allele frequency change regions are labeled and bolded if they are implicated in all three sampled populations. **(b)** Dot plots show two of the *Cyp* genes from panel (a) with population-specific expression. Each subpanel gives the combination of sampled population environment and assay conditions (selection environment, assay environment; ex. R.C is rotenone-evolved on a control assay environment). Read counts on the y-axis were normalized for library size and composition.

The limited overlap in total DEGs between the populations, for both the evolved rotenone-induced and constitutive transcriptional responses (Table S8), may indicate divergence in the transcriptional selective response and therefore functional redundancy in the associated genes. To identify potentially redundant genes for rotenone resistance, we performed pairwise differential expression analyses between rotenone-evolved populations on the rotenone assay environment. There were more DEGs between rotenone-evolved populations on the rotenone assay environment than between the control-evolved populations on the control assay environment (Figure S14). To identify candidate genes contributing to differences between rotenone populations, we considered genes that were differentially expressed between populations and located in regions with rotenone-associated allele frequency changes. Two of the pairwise population contrasts, 2A3−1A3 and 2A2−2A3, had higher counts of DEGs located in regions associated with selection than expected by chance (19 of 47 DEGs, *p* = 0.0002 and 27 of 89 DEGs, *p* = 0.0038, respectively). Among the candidate DEGs were additional genes in the cytochrome P450 family that were up-regulated uniquely in one population but not the others (Figure 4b). In contrast, the 2A2−1A3 comparison identified DEGs, but the total DEG count in regions under selection was not greater than expected by chance (18/72 *p* = 0.0851, Figure 4b). These findings suggest that among the transcriptional changes in detoxification genes, not all are required for rotenone resistance, consistent with functional redundancy.

## Discussion

In this study, we investigated how historical contingency affects the repeatability of adaptation to the insecticide rotenone. To do so, we tracked allele frequencies across 24 experimental populations of *D. melanogaster* through 60 generations of evolution. Each population descended from a common ancestral population and therefore shared standing genetic variation, mirroring how recently diverged populations are often structured in nature. In each of the 12 rotenone-evolved populations, we found evidence for pervasive incomplete selective sweeps from standing genetic variation, a hallmark of polygenic adaptation [5]. Genomic regions associated with selective sweeps showed both contingent and parallel responses to selection across divergent population histories. Our results suggest that the repeatability of polygenic adaptation among recently diverged populations, and the genetic mechanisms underlying it, are shaped jointly by the population genetic context and the genetic architecture of the trait under selection.

The selective response to rotenone involved fewer than 300 SNPs in physically linked regions, considerably fewer than the tens of thousands of SNPs reported to respond to selection in high-sugar and high-temperature environments [12, 18]. This constrained genomic response relative to the response to broad physiological stressors likely reflects the limited number of selective targets underlying insecticide resistance, which are often genes involved in detoxification or target biochemical pathways [41, 42]. Analysis of RNA-seq data showed that changes in allele frequencies in response to selection were accompanied by transcriptional changes in detoxification genes in the cytochrome P450 (*Cyp*) and UDP-glycosyltransferase (*Ugt*) families. We also found changes in Bomanin (*Bom*) and Turandot (*Tot*) family genes, which are not typically associated with insecticide detoxification but have been implicated in tolerance of toxic damage and stress [50]. We did not find evidence for transcriptional changes in mitochondrial Complex I related genes, the biochemical target site of rotenone. The concentration of the transcriptional selective response in detoxification and stress tolerance genes, rather than Complex I subunits, may reflect differences in the availability of standing genetic variation at the onset of selection. Complex I genes are under stronger purifying selection due to substantial functional constraint [51], and are therefore expected to harbor less standing variation, presenting fewer accessible targets for selection [52]. This asymmetry in standing variation may be compounded by physical genome architecture, as members of the *Cyp* gene families cluster closely along the chromosome relative to nuclear-encoded Complex I genes (Figure 4a). Selective sweeps in regions harboring many physically adjacent detoxification genes suggest that linked adaptive variation in several functionally related genes may confer greater selective advantage than a single Complex I gene. Our findings of a limited selective response are consistent with polygenic adaptation theory, which predicts that mutational target size influences the number of loci involved in an adaptive response [5]. However, which loci respond predictably is also shaped by the availability of standing variation and the physical positioning of selective targets along the genome.

We observed striking levels of parallelism in response to rotenone selection. Parallel “soft” selective sweeps arose from alleles that were segregating at the onset of selection, consistent with expectations that evolution is more repeatable when populations share beneficial alleles [9, 11]. Additionally, the relatively simple genetic architectures of rotenone resistance identified here may also have contributed to the observed levels of parallelism [11]. The core set of genes showing parallel transcriptional changes in response to rotenone selection was largely composed of *Cyp* detoxification genes. This implies that a specific subset of these genes plays a key role in rotenone detoxification, concordant with previous studies positing that *Cyp* paralogs are functionally distinct [43]. Our results suggest that when the genotype-phenotype map is non-redundant, as may be the case for core detoxification genes specific to a given insecticide, adaptation is more likely to be parallel at these loci, especially when standing variation is shared between populations.

Despite strong phenotypic convergence and evidence for parallelism across population histories, the genetic basis of adaptation at particular genomic regions was contingent on population history. The role of historical contingency in evolution has been emphasized extensively in microbial experimental evolution [13]. More recently, evidence for contingency has also been accumulating in experimental sexual populations initiated with founders from geographically distinct populations [16, 31, 32]. Here, across recently split populations, we observed that more closely related populations were more likely to adapt in parallel. This trend held for older population splits that separated populations by 18 generations, but younger splits that separated populations by 6 generations did not produce nested contingent responses. These results suggest that contingency becomes more important as populations diverge and accumulate sufficient genetic differentiation, consistent with the expectation that repeatability decreases as populations become more distantly related [9].

The contingency we observe could arise through several non-mutually exclusive mechanisms. First, historical contingency may be attributable to epistasis, which has recently been shown to influence allele trajectories in polygenic adaptation [18]. Second, contingency may reflect populations adapting from different standing variation, where historical differences in allele frequencies influence the realized trajectories. The preselection differentiation we observed at contingent regions is consistent with both of these explanations, but distinguishing between them would require individual genotype data. Moreover, alternative genetic routes across population histories may have been enabled by functional redundancy in a subset of the detoxification genes [12]. From analysis of RNA-seq data, we found that peripheral to a core set of shared detoxification genes were additional *Cyp* genes that were private to certain lineages, suggesting some functional redundancy among genes that confer rotenone resistance. There is also a possibility that differences in segregating inversions within the populations at the onset of selection may have affected losses in diversity associated with population history. The majority of the nuclear chromosomes in the base population had standard chromosomal arrangements; however, several of the founding nuclear chromosomes carried common inversions: In(3R)K, In(3R)Mo, In(3R)P (Table S10, [53]). Most notably, In(3R)P (12.2–20.5 Mb) overlaps the selective sweep on chromosome arm 3R (3R:18.96-20.39). However, the estimated backgrounds increasing in frequency in this window, DGRP375, have the standard arrangement (Table S10), suggesting that In(3R)P did not directly carry the adaptive haplotype. Nonetheless, the inversion may have shaped this region in two ways. First, the reduced recombination associated with In(3R)P may have affected the width of the observed selective sweeps [54] and the populations in which sweeps occurred. Second, In(3R)P may have carried deleterious alleles, such that selection against the inverted background indirectly allowed the standard-arrangement Bei54 and DGRP375 haplotypes to sweep, producing a loss of diversity. Future work disentangling the relative contributions of epistasis, standing variation, genetic redundancy, and structural variation, through phased, individual-level genomic data, will help inform predictions of when and why evolutionary outcomes diverge.

Rotenone selection provides an empirical case study of the “middle ground” between adaptation at a single locus and highly polygenic adaptation, while also revealing how repeatable such intermediate adaptation is. Our results support the theoretical prediction that for a moderate number of selective targets, adaptation is dominated by incomplete sweeps with large allele frequency changes that exhibit considerable parallelism [5,7]. An important consideration for extending these results to natural populations is the elevated linkage disequilibrium (LD) expected under our experimental design. Although replicate populations underwent 20 generations of free recombination prior to the onset of selection, LD decays slowly at population sizes on the order of 10k and is expected to persist over substantial genomic distances [55]. This affects the interpretation of the parallelism and contingency we observe: parallelism across replicates may reflect shared linkage blocks responding to selection rather than independent responses at the same causal variant; and contingency may instead arise from different haplotype backgrounds carrying alternative alleles linked to the same target. The findings from the RNA-seq analysis provide little support for these possibilities, but without access to the true causal variants there is no certainty. In natural populations, where divergence times encompass orders of magnitude more generations of recombination and effective population sizes (*N_e_*) are typically larger, loci may act more independently and therefore potentially reduce the repeatability of adaptation. A related limitation is that, because we sequenced pooled individuals, we could not directly measure LD or phase haplotypes in our populations; instead, we estimated founder frequencies using variant calls from previously sequenced lines. We found associations between the predicted founder frequencies and SNP-based tests of parallelism, providing evidence that we are capturing information about the original haplotypes. As previously argued [11], we posit that leveraging information about the linkage structure of a population is necessary to make predictions about the genetic basis of adaptation for polygenic traits. The importance of haplotype context for complex trait genetics is increasingly recognized in human GWAS, where local ancestry-aware methods have demonstrated that failing to account for population-specific linkage structure leads to biased effect size estimates and reduced power to detect true causal variants [56, 57]. Moreover, our observation that the genetic basis of rotenone resistance involved primarily detoxification and stress genes rather than the target-site variants in mitochondrial Complex I emphasizes that the genomic response to selection does not necessarily correspond to a researcher’s expectation of the most likely functional target. Instead, predicting targets of selection requires a systematic understanding of functional constraint on selective targets and the availability of adaptive variation. Future efforts to predict the genetic basis of adaptation should consider the functionally available standing variation and the local linkage context in which this variation exists.

## Methods

### Population Cage Protocol

#### Genetic cross of founder lines

The 44 F1 founder lines were established by crossing virgin females from individual lines of a diverse set of inbred wild lines to males from two standard laboratory lines. Nineteen of the female donor lines were from a set originally characterized as the “Global Diversity Lines” (GDLs) [58]: 10 *D. melanogaster* (*D. mel*) lines from Beijing, China and 9 from Zimbabwe (*D. mel*). The remainder of the female donor lines had a *w*^1118^ nuclear genome and various mitochondrial genotypes: Zim53 from Zimbabwe [59], *D. simulans* (*D. sim*) Hawaii (mitochondrial haplotype *siI* [59], mitonuclear construction described in [60]) and *D. yakuba* (*D. yak*) (mitonuclear construction described in [61, 62]). Males came from two common *D. mel* laboratory lines, DGRP375 and OreR. Crosses were performed in one direction so that mitochondrial genotype diversity was maintained by maternal inheritance. Prior to any genetic crosses, we first removed *Wolbachia* from each line by treating them with tetracycline for two generations. PCR assays post treatment and again 2 years later confirmed the absence of *Wolbachia*.

Each F1 founder line carries a predictable chromosomal composition reflecting its two inbred parents. Since the GDL female donors, the additional mitonuclear constructs, and the two male lab lines (OreR and DGRP375) were fully inbred, every F1 individual receives exactly one haploid chromosome set from each parent. For the autosomes and X chromosome in females, there is an initial composition of 22.7% variation from *D.mel* Beijing lines, 20.5% from *D.mel* Zimbabwe lines, 25% from DGRP375, 25% from OreR and 6.8% from *w*^1118^. In males, the X chromosome will instead have 45.4% variation from Beijing lines, 40.9% from Zimbabwe lines, and 13.6% from *w*^1118^, and the Y chromosome will have 50% OreR and 50% DGRP375 composition. Maternal inheritance of mitochondrial DNA results in a composition of 45.5% variation from Beijing lines, 45.5% from Zimbabwe lines, 4.5% from *D. sim* and 4.5% from *D. yak*. Any subsequent generations introduce Mendelian segregation and recombination across the genome, and differential viability or fertility under laboratory conditions can further alter allele frequencies in unpredictable ways, making expectations beyond the F1 (base population) uncertain. All genotypes described are detailed in Table S11.

#### Population cage initiation and splitting

All 44 F1 founder lines were combined into a single population cage and allowed to freely outcross for one generation. We refer to their offspring as F1 of the population cages. At generation F2, the populations were doubled by brooding the F1 population twice through two sequential 24 hour egg lay periods. This process was repeated at generation F14, where each of the two initial populations was split into four populations. At generation F17, each population was brooded three times to create a total of 12 populations. Populations were brooded for a final time at generation F20 to create the final set of 24 populations for the selection experiment on rotenone. Thereafter, 12 pairs of populations were maintained, each assigned a cage ID reflecting its historical lineage: the first number denotes the F2 split, a letter (A/B) the F14 split, and a final number the F17 split, followed by a letter indicating diet treatment, C for control or R for rotenone (e.g., 1A1C, 1A1R, 2B2C, 2B2R). The 20 generations of evolution preceding selection additionally served to breakdown the long, linked haplotypes associated with initiating populations from F1 hybrids. Given the average recombination rate of approximately 2.5 cM/Mb in *D. melanogaster* [63], and the absence of recombination in males, we expect admixture tracts to have been reduced to a mean length of 2-4 Mb after 20 generations (approximated as 1/(*rt*) Mb, where *r* is the recombination rate in Morgans per Mb and *t* is the number of generations).

#### Population cage maintenance and rotenone diet

Prior to generation F20, all populations were maintained on a standard lab diet. The diet contains 1.8 g agar, 5 g SAF yeast, 10.4 g yellow cornmeal, 22 g sucrose, 0.9 tegosept in 4.5 ml 95% ethanol, cooked in 200 mL of deionized water. Larger batches were scaled up with the same ratios. 15 standard fly rearing bottles (30 mL of food per bottle) were in each cage and cages were kept in a 25°C incubator with a 12 hour light-dark cycle. Every two weeks, new bottles were replaced in the cages and adults were allowed to lay eggs for about 24 hours. We estimate census sizes for populations were between five and ten thousand individuals. The egg bottles were then removed and adults were collected by first placing cages in a −20°C freezer and then moving individuals to a −80°C freezer for long-term storage. By removing adults every generation after egg collection, the generations were non-overlapping. At generation F20, 12 of the 24 populations were switched to a rotenone selection regimen, in which 25*µ*M rotenone was added to the standard laboratory diet. This concentration was chosen because it is well below the lethal dose (<750 *µ*M) yet still causes developmental delays, imposing selection without killing enough individuals to risk population collapse [46]. Both diets were supplemented with additional yeast paste added to the top of the food at a 5g:100mL yeast to water ratio with the appropriate concentration of rotenone added for the rotenone populations. From the observation that animals were much slower developers on this diet, we initially increased the generation cycle time from two weeks (14 days) to 15 days in the rotenone populations to prevent population loss or diversity loss at the beginning of the experiment. This shifted the rotenone and control populations out of sync in real-time and is reflected in the two generations of separation in the phenotype experiments that were done at the same time. At generation F29, we observed that development time on rotenone began to shorten across the rotenone populations, so we increased the rotenone concentration by 5 *µ*M each generation until it reached 100 *µ*M at F44. We chose this final dose so that control and rotenone-evolved populations could be compared at the same concentration, since higher doses yielded too few animals in unadapted populations. At F44, we also returned the populations to a two-week generation cycle, as development time on rotenone had shifted toward a faster, resistant phenotype.

### Phenotypic assays

#### Measuring development time of all populations

To assess resistance to rotenone, we used density-controlled development time assays from a sample of individuals from each population. The assay was performed at generations F50 and F79 for the control populations and F48 and F77 for the rotenone populations. The two generation difference is attributable to the initial one day difference in generation cycle time between treatments. Assays for both treatments were performed on the same days under the same environmental conditions. Eggs were collected from cages by placing solid grape juice agar plates with yeast paste in all population cages for 5 hours. The plates were then removed from the cages and 40 eggs per replicate were deposited into 6-8 replicate vials containing either the control diet or the rotenone diet. At generations F48/F50, there were three vial replicates per population per treatment and at generations F77/F79, this was increased to five per population per treatment. The number of animals that reached any pupal stage (P1≤ as defined by [64]) was counted twice daily at fixed time points spaced 10 hours and 14 hours apart within each 24-hour period following depositing the eggs. The final estimation of development time was a weighted average time between the initial egg lay and pupal count. We tested for differences between population histories, generation, exposure treatment, and the environment the population was evolved under using the following mixed-effects linear model:

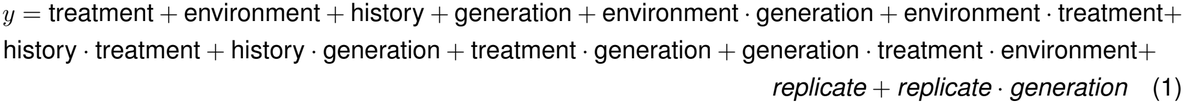

where *y* is the average development time for all animals in a single vial. Because vials from the same replicate population were assayed at both generations, and vials assayed at the same generation shared a population, assay date and rearing batch, vials were not independent observations. We therefore included two nested random intercepts: one for the replicate population (nested within environment), which links the two generations of the same population, and one for each replicate population × generation combination, which groups the vials assayed from a population at a given generation. Generation was modeled as a fixed effect because it had only two levels (F48/F50 and F73/F75), too few to estimate a variance component, and because its interactions with treatment and environment were of direct interest. Effects that vary between populations or generations (environment, history, generation and their interactions) were thus tested against variation among population × generation units rather than among vials. We implemented these models using the R package lme4. Fixed effects were tested using Type III ANOVA with Satterthwaite degrees of freedom approximation as implemented in lmerTest (v3.2-1). We compared all 24 pairwise estimated marginal means within environment and population history groups for each treatment and generation combination (*C*(4, 2) = 6 pairwise combinations of treatment and generation within each of the 4 environment and population histories). We estimated the marginal means using the emmeans R package (v2.0.2) and applied a Bonferroni correction for the 6 contrasts within each group using the *contrast* function.

#### Assessing dominance of rotenone resistance

We performed F1 reciprocal crosses between virgins collected from five population pairs to assess dominance of the resistant genotype over the sensitive genotype. We collected virgins from the following lineage pairs: 1A1, 1B1, 2A1, 2A2, and 2B1 by withholding two bottles from the populations at generations F75 and F73 for control and rotenone, respectively. Virgins were collected from each bottle, sorted, and held in vials prior to setting up the crosses. Withheld bottles were returned to cages after a sufficient number of virgins were collected. We performed a total of four crosses for each population pair (♀×♂): control×control, control×rotenone, rotenone×control, rotenone×rotenone. Each cross had three replicates per population and consisted of ~15 males and ~15 females per cross that were mated over a 24 hour period. Animals from each replicate cross were then flipped into empty bottles and starved for one hour. Directly following the starvation period, animals laid eggs on solid grape juice agar plates with yeast paste for five hours. We then combined eggs across the replicate crosses and deposited 30 eggs in three vials per diet condition. The development time measurements then proceeded as described in the previous section.

To test for differences in development across treatments and crosses, we used a mixed effect linear model:

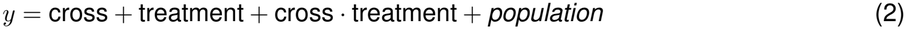

where the cross term was a factor with four levels for each type of cross (C×C, C×R, R×C, R×R) and the population term was a random effect of the population pair from which individuals were sampled. We then compared the estimated marginal means of each pairwise contrast using the emmeans R package (v2.0.2) and applied a Bonferroni correction for the number of total contrasts.

### DNA sequencing and analysis

#### DNA extraction and sequencing

A random sample of 200 males were collected for sequencing from all populations at generations F2, F16, F20, F22, F40, F50, and F60. Animals were sorted by sex on ice blocks after storage in a −80°C freezer. DNA was extracted from homogenized pools of whole animals using a chloroform/phenol-based protocol as described in [65]. The library preparation and sequencing were performed by Azenta/GENEWIZ. Libraries were sequenced to 50x coverage on an Illumina platform using 150 bp paired-end reads.

#### Processing of DNA sequencing data

Quality control was performed by Azenta/GENEWIZ and raw read quality was further verified by manually inspecting FastQC (v0.12.1) reports before and after filtering. We removed low quality reads using the filters quality ≥20 and length ≥50 following [66]. Reads were aligned to the *D. melanogaster* reference genome (release 6.32; FlyBase) in paired-end mode using BWA-MEM (v0.7.17) [67]. Aligned reads were then converted to the pool-seq sync “allele count” format using PoPoolation2 [68] with a minimum mapping quality filter of 20.

#### Analysis of population structure introduced by splitting events

Populations in this experiment were related through splitting events at generation F2 and F14. To quantify the population structure introduced by these events, we first calculated *F*-statistics using the R package poolfstat (v3.1.0). *F_ST_* measures genetic differentiation among populations as the proportion of total allele frequency variance that lies between populations, with values near 0 indicating similar allele frequencies and larger values indicating greater divergence. We estimated genome-wide *F_ST_* values between every pair of pooled sampled at the same generation (F2, F16, and F20) using the *computeFST* function in poolfstat with the Anova estimator. This estimator extends the Weir and Cockerham analysis-of-variance approach to account for two layers of sampling error specific to pooled sequencing, the finite number of chromosomes in each pool and the finite number of reads at each SNP, which would otherwise inflate apparent differentiation even between replicate samples of the same population. Additionally, poolfstat computes the genome-wide value as the ratio of the summed per-SNP variance components, which avoids the bias of averaging per-SNP ratios. We restricted our analysis to the autosomes and SNPs with read coverage between 10 and 200 with a minor allele frequency of 0.01. Because the F2 and F14 splits created nested relationships among populations, we also calculated hierarchical *F*-statistics, which separate differentiation among populations within a group (*F_SG_*) from differentiation between groups of populations sharing an ancestral population (*F_GT_*), distinguishing divergence due to shared ancestry from population-specific divergence. The calculation of these statistics were done with poolfstat using the Anova estimator at generation F20 and 40 generations after selection at F60 with the same filtering as the *F_ST_* calculation. We obtained standard errors and 95% confidence intervals for the genome-wide values with a block jackknife over blocks of 5,000 consecutive SNPs. Hierarchical statistics were also computed in 500-SNP windows to test for relationships between structure at generation F20 and allele frequency changes associated with selection.

We additionally used a local PCA approach that has been previously described as an alternative to *F_ST_* to detect population structure as implemented in the R package lostruct [49]. We ran this analysis on pools from generation F20. We retained autosomal SNPs with no missing pool and a mean frequency between 0.01 and 0.99 across the pools, and divided each chromosome into non-overlapping windows of 500 consecutive SNPs, dropping the short window at the end of each chromosome. In each window, we centered the frequencies at each SNP and computed the 24 × 24 covariance matrix among pools using the *cov_pca* function in lostruct. From it we took the first two principal components (eigenvectors and eigenvalues using base R *eigen*). We then measured the dissimilarity between each pair of windows as the Frobenius norm of the difference between their rank-2 approximations of the covariance matrix using the *pc_dist* function in lostruct. The window-by-window distance matrix was summarized with classical multidimensional scaling (MDS) on two axes with the *cmdscale* function in the stats R package.

#### Identification of loci associated with selection

We tested each bi-allelic site in the genome for association with rotenone selection using two models fitted per SNP: a quasibinomial generalized linear model (GLM) and a binomial generalized linear mixed model (GLMM). Tests of allele frequency differences in pooled sequencing data are prone to inflated false positive rates, because read counts exceed the number of chromosomes sampled in each pool and because heterogeneity among replicates, such as that caused by drift, can be mistaken for a consistent treatment effect. Quasibinomial GLMs, which estimate an overdispersion parameter rather than assuming binomial variance, have been previously shown to produce approximately uniform null *p*-value distributions and the highest true positive rates, and they also permit standard multiple testing corrections [47].

We fit the quasibinomial GLM with the following model structure:

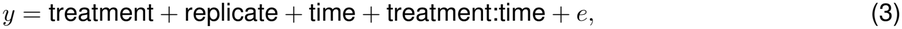

where *y* gives the counts of ‘A’ and ‘a’ alleles, treatment, replicate, and time are the treatment (control or rotenone), replicate (population history), and generation effects respectively, treatment:time is their interaction, and *e* is a quasibinomially distributed error term with an extra dispersion parameter, *ϕ*, estimated from the data. We tested the treatment:time interaction, which asks whether allele frequencies changed over time differently under rotenone than under control conditions, and separates the response to selection from changes shared by both treatments (e.g., drift and general laboratory adaptation). This is analogous to the contrast between the base and evolved populations in [47], but with control populations used to account for changes that are not specific to rotenone. Because *ϕ* is estimated, we obtained *p*-values for the treatment:time interaction from an *F*-test comparing the full model with the reduced model:

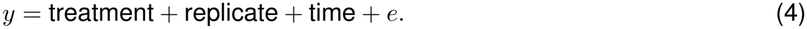

The GLM treats each sequenced pool as an independent observation; however, the unit of replication is the population. Samples from the same population are not independent, because later allele frequencies descend from earlier ones and drift accumulates along each lineage after the split. The *F*-test therefore compares the interaction against residual variation among 120 samples, not among 24 populations, and its *p*-values are expected to be anti-conservative. However, population-specific trajectories cannot be added to the quasibinomial model as random effects, because a quasi-likelihood specifies only a mean-variance relationship and not a probability distribution, so it provides no likelihood over which random effects can be integrated. Modeling each population’s trajectory with fixed effects instead would leave no residual variation against which to test the interaction at the level of populations. To account for population-specific drift, we also fit a binomial GLMM, in which random effects for populations capture non-independence among samples from the same population and an observation-level random effect captures extra variation. For each SNP, we fit the following model:

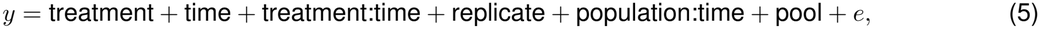

where treatment, time, and treatment:time are fixed effects as above, replicate (random intercept), population:time (random slope), and pool (observation-level random intercept) are random effects, each assumed to be normally distributed with a mean of zero, and *e* is a binomially distributed error term. The random intercept for replicate gives the two populations of a replicate a shared baseline at F20. The random slope for population:time gives each population its own trajectory after the split, starting from the shared baseline at the start of selection. The observation-level random effect for pool (one level per pool) absorbs variation beyond binomial sampling arising from pooling and sequencing. With this structure, the treatment:time effect is evaluated against variation in trajectories among populations, not among individual samples. We fit the model with the function *glmer* in the R package lme4, with time scaled to units of 10 generations, and obtained *p*-values for the treatment:time interaction from a likelihood-ratio test comparing the full model with the model lacking the interaction:

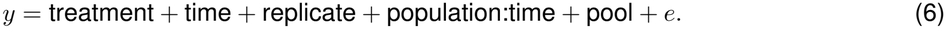

Both models were implemented using custom versions of the PoolFreqDiff scripts [47]. We retained bi-allelic sites with a coverage of *>* 30 and *<* 200 reads in every sample, at which each of the two alleles had at least 300 reads summed across all samples and any third allele or deletion had fewer than 300 reads. Raw read counts were used without rescaling, and a count of 1 was added to every cell at sites where any allele count was zero. To define physically adjacent regions of significant SNPs, we grouped sites that were significant after Bonferroni correction (*P <* 0.05/145,512) by complete-linkage hierarchical clustering of their positions within each chromosome with the function *hclust* in the stats R package. Then we cut the resulting tree at 4 Mb so that no two SNPs in a cluster were more than 4 Mb apart using the *cutree* function in the stats R package, and discarded clusters containing fewer than five significant SNPs.

To estimate heterozygosity, we first used the *calfreq* function within the popoolation2helper toolkit [69] to calculate the allele frequency for all bi-allelic sites with minor allele frequency *>*0.01. We then used a custom Python script to estimate heterozygosity in sliding windows (200 kb width, 20 kb step-size) with a minimum of 50 SNPs per window.

#### Parallel genetic changes

The eigenanalysis of allele frequency changes was implemented with the R package afvaper (v0.2.1) [48]. As per the package requirements, tests were performed on each chromosome arm separately. Chromosomes were divided into non-overlapping windows of 500 SNPs and we constructed an allele frequency (AF) change matrix by using the AFs obtained with the popoolation2helper toolkit ([69]) with minor allele frequency *>*0.01. We were interested in changes in allele frequencies that were parallel in the rotenone populations but did not also increase in the control populations. For this reason, for each population pair we decomposed the matrix *A* of differences of differences between AFs,

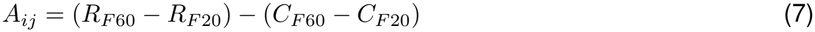

where each element for allele *i* and population replicate *j* is the difference between the change in allele frequency from F20 to F60 for rotenone (*R*_*F*60_ − *R*_*F*20_) and control (*C*_*F*60_ − *C*_*F*20_) populations.

To generate a null distribution, 10,000 windows were constructed by randomly sampling genomic positions and randomly permuting the population labels using the *calc_AF_vectors* function. Eigendecomposition was applied to both the null and empirical windows and for each window, the proportion of variance explained by the first and second eigenvectors was calculated as each eigenvalue divided by the sum of all eigenvalues for that window (EV1/ΣEV, EV2/ΣEV). Empirical significance thresholds were derived from the 99th percentile of the null EV*_i_*/ΣEV distribution.

#### Founder frequency estimation

We leveraged the previously sequenced parents of founder lines to estimate founder frequencies from the pooled sequencing reads. Short reads from all of the lines were obtained from NCBI (PRJNA268111 for GDLs, PRJNA1377152 for OreR and DGRP375, and w^1118^ (pending publication to NCBI)). Reads were handled using the same pipeline described in the section “Processing of DNA sequencing data”. Variants from the aligned reads were called using a standard GATK pipeline, with base recalibration performed using known variants from the DGRP freeze 2 data [70], and final variant filtering applied according to GATK’s recommended hard-filtering parameters [71]. The resulting VCF file was then converted to a table using the BCFtools *query* function, along with a custom awk script, that encoded the reference allele as 1 and the alternative allele as 0 for all SNPs. This coding was used so the table of variants could be combined with the sync format. The original GDL lines had high levels of heterozygosity as reported by [58]. Heterozygous sites were therefore masked and any site with at least one heterozygous founder was dropped from the SNP table. This gave a sparse SNP set for frequency estimations, so we increased the window size accordingly. We then adapted the fly_XQTL script *haplotyper.limSolve* [72] to estimate the optimal vector of haplotype frequencies using a window size of 200 kb and a step size of 20 kb. For all SNPs within each window, a Gaussian weighting scheme was applied such that the 500 SNPs closest to the window center accounted for 50% of the total weight. Founder frequencies were then estimated for every population for both treatments at F20 and F60.

#### Mitochondrial DNA analysis

We used the same variant calling pipeline as described for the nuclear DNA with the ploidy changed to one. Reads were obtained from the previously sequenced lines [46, 58] (*D. yakuba* and *D. simulans* siI) with the addition of assembled Zim53 mtDNA (KP843854.1). The assembled genome was aligned to the reference and converted to a vcf file that was later merged with the remaining variant calls using bcftools (v1.21).

The mitochondrial DNA (mtDNA) haplotype frequencies were estimated from pooled sequencing data using constrained least-squares optimization. For each population sample, the observed alternate allele frequency at each informative SNP position *f̂_i_* was extracted from the PoPoolation2 sync file. A binary SNP-by-haplotype matrix *P* was constructed from the founder haplotypes, where each entry *p_ij_* encodes whether haplotype *j* carries the alternate (1) or reference (0) allele at position *i*. Vectors of haplotype frequencies *x* were estimated by minimizing the sum of squared deviations between observed and model predicted SNP frequencies,

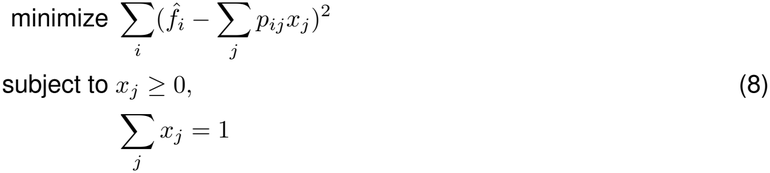

where the constraints ensure that all haplotype frequencies are non-negative and sum to 1. Optimization was performed using the COBYLA algorithm (Constrained Optimization BY Linear Approximations) as implemented in the nloptr (v2.2.1) R package, initialized with equal frequencies across haplotypes. Solutions were renormalized to sum exactly to one after convergence.

The effects of treatment, generation, and their interaction on the overall composition of mtDNA frequencies were tested using a distance-based permutation ANOVA. The data was first transformed using a centered log-ratio (CLR) which allows compositional data to be compared in Euclidean space. The permutation test permuted labels at two levels: within each treatment-population group where time points were permuted as cyclic shifts preserving the temporal autocorrelation between adjacent generations and within each population pair the two treatment labels were permuted. The test was implemented using the *adonis2* function in the vegan (v2.7.3) R package on the Euclidean distance matrix of the CLR-transformed data and each term was tested marginally to obtain a *p*-value. 10,000 total permutations were performed and we verified that the significant treatment by generation interaction term was not due to differences in multivariate dispersion with the function *betadisper* and found no significant differences using *permutest*. We additionally performed Principal Coordinates Analysis (PCoA) on the CLR-transformed Euclidean distance matrix of haplotype frequencies using the *capscale* function in vegan.

### RNA sequencing and analysis

#### RNA extraction and sequencing

Adults from the development time phenotype assay at generations F75/F73 for control/rotenone population pairs 1A3, 2A2, and 2A3 were collected for RNA-sequencing. Samples of individuals from all six populations had been exposed to both control and rotenone (100*µ*M) diets and were grown on these diets in a density-controlled environment. Adults were collected within 12 hours of eclosion and immediately transferred to a −80° C freezer. For each treatment combination, approximately 10 females were sorted on ice into three replicates (30 total animals) for extraction. Individuals from control populations had poor survival on rotenone diets, so there were fewer individuals sequenced per replicate (1A3: 7,7,8; 2A2: 5,5,5; 2A3: 9,8,8). RNA was extracted from homogenized whole flies preserved in TRIzol reagent (Thermo Fisher) using the Direct-zol™ RNA Microprep kit (Zymo Research) following the manufacturer’s protocol. Sample QC, library preparation and sequencing were performed by Azenta/GENEWIZ. Libraries were sequenced on an Illumina platform using 150 bp paired-end reads, yielding approximately 30 million read pairs per sample.

#### Processing of RNA sequencing data

For all raw RNA-seq reads, adapter sequences were trimmed and low quality reads were removed using Trim Galore (v0.6.10) with Illumina adapter trimming, a minimum quality score of Q20, and a minimum read length of 25 bp. Read quality was further verified by manually inspecting FastQC (v0.12.1; Andrews, 2010) reports before and after trimming, with all samples showing improved quality metrics following trimming. Trimmed reads were aligned to the *D. melanogaster* reference genome (release 6.32; FlyBase) using STAR (v2.7.10b) in two-pass mode. Gene-level read counts were quantified from aligned BAM files using featureCounts (Subread v2.0.2), counting reads mapping to exonic regions and summarizing to the gene level using the *D. melanogaster* BDGP6.32 genome annotation (release 109). Only read pairs where both mates were successfully aligned were counted, and reads mapping to multiple features were excluded. On average, 84% of read pairs were successfully assigned to annotated genes.

#### RNA differential expression analysis

Within each population sample, we performed MDS on the gene count data using the stats package in R (v4.5.2) and dropped the following libraries from the following analysis: 2A2.R.C.2, 2A2.C.R.1, and 2A3.R.C.1 (population.genotype.exposure.replicate), which were outliers in MDS space. To quantify differential expression across the four conditions, we used DESeq2 (v1.50.2). Since we were primarily interested in comparing and contrasting the three populations that we sequenced, we fit a DESeq2 model with a single “Group” term that combines the population, evolved environment, and treatment exposure into a single term. This allowed for dispersion estimates across all libraries simultaneously and flexible contrasts between groups of interest. We used Bonferroni correction on the p-value with *α* = 0.05. We calculated if DEGs non-randomly overlapped regions of selection identified through allele-frequency changes using a custom R script permutation test. Here, we used the GenomicRanges (v1.62.1) package to get overlaps between linked selection regions and known gene boundaries using a *D. melanogaster* GTF file (release 6.57; FlyBase). To test an observed overlap of *x/n* genes, we randomly drew *n* genes 10,000 times from the “gene-universe” of all expressed genes in the dataset to generate a null distribution. We obtained a *p*-value for the observed overlap *x* by dividing the number of times *x* exceeded the overlap of the random draw by 10,000.

## Acknowledgments

The work has been supported by grants from NIGMS: MIRA R35GM139607 to D. M. R., L. J. D. was supported by NIH T32 GM128596 and an NSF Graduate Fellowship (2023-2025). D. M. R. acknowledges support of COBRE award P20GM109035. We would also like to thank all of the undergraduate researchers that assisted in population cage maintenance.

## Data Availability

Code for data analyses and to reproduce all figures are available at the GitHub site (https://github.com/leahdarwin/gdlPopCage). DNA short reads from pooled sequencing have been deposited to the NCBI SRA (pending upload). Processed data files and additional phenotype data have been deposited to a public data repository (pending upload). The authors affirm that all analyzed data necessary for confirming the conclusions of the article are present within the article, figures, tables, supplementary information and GitHub site. Drosophila strains are available upon request from David Rand.

## Author Contributions

L. J. D. conceptualized the study, wrote the manuscript, designed experiments, carried out the data analysis, maintained the population cages, performed phenotype assays, and prepared DNA/RNA. C. P. B. performed phenotype assays, designed experiments, contributed scripts for data analysis, and edited the manuscript. F. A. L. constructed the lines, initiated the population cages, and designed experiments. R. Z. B. prepared RNA. Y. R. prepared DNA, contributed scripts for data analysis, and edited the manuscript. D. M. R. conceptualized the study, initiated the population cages, and edited the manuscript.

## Competing Interests

The authors declare no competing interests.

## Notes

### Competing Interest Statement

The authors have declared no competing interest.

## References

[1] Peter M. Visscher, Naomi R. Wray, Qian Zhang, Pamela Sklar, Mark I. McCarthy, Matthew A. Brown, and Jian Yang. 10 Years of GWAS Discovery: Biology, Function, and Translation. The American Journal of Human Genetics, 101(1):5–22, July 2017.

[2] Evan A. Boyle, Yang I. Li, and Jonathan K. Pritchard. An Expanded View of Complex Traits: From Polygenic to Omnigenic. Cell, 169(7):1177–1186, June 2017.

[3] John Maynard Smith and John Haigh. The hitch-hiking effect of a favourable gene. Genetical Research, 23(1):23–35, February 1974.

[4] Jonathan K. Pritchard and Anna Di Rienzo. Adaptation – not by sweeps alone. Nature Reviews Genetics, 11(10):665–667, October 2010.

[5] Ilse Höllinger, Pleuni S. Pennings, and Joachim Hermisson. Polygenic adaptation: From sweeps to subtle frequency shifts. PLOS Genetics, 15(3):e1008035, March 2019.

[6] Laura Katharine Hayward and Guy Sella. Polygenic adaptation after a sudden change in environment. eLife, 11:e66697, September 2022.

[7] Ilse Höllinger, Benjamin Wölfl, and Joachim Hermisson. A theory of oligogenic adaptation of a quantitative trait. GENETICS, 225(2):iyad139, October 2023.

[8] William R Milligan, Laura K Hayward, and Guy Sella. When should adaptation arise from a polygenic response versus few large effect changes?, May 2025.

[9] Magdalena Bohutínská and Catherine L. Peichel. Divergence time shapes gene reuse during repeated adaptation. Trends in Ecology & Evolution, 39(4):396–407, April 2024.

[10] Molly K. Burke, Gianni Liti, and Anthony D. Long. Standing genetic variation drives repeatable experimental evolution in outcrossing populations of Saccharomyces cerevisiae. Molecular Biology and Evolution, 31(12):3228–3239, December 2014.

[11] Christian Schlötterer. How predictable is adaptation from standing genetic variation? Experimental evolution in Drosophila highlights the central role of redundancy and linkage disequilibrium. Philosophical Transactions of the Royal Society B: Biological Sciences, 378(1877):20220046, April 2023.

[12] Neda Barghi, Raymond Tobler, Viola Nolte, Ana Marija Jakšić, François Mallard, Kathrin Anna Otte, Marlies Dolezal, Thomas Taus, Robert Kofler, and Christian Schlötterer. Genetic redundancy fuels polygenic adaptation in Drosophila. PLOS Biology, 17(2):e3000128, February 2019.

[13] Zachary D. Blount, Richard E. Lenski, and Jonathan B. Losos. Contingency and determinism in evolution: Replaying life’s tape. Science, 362(6415):eaam5979, November 2018.

[14] W. G. Hill and Alan Robertson. Linkage disequilibrium in finite populations. Theoretical and Applied Genetics, 38(6):226–231, June 1968.

[15] Nicolas M. Ayala, Maximilian Genetti, and Russell Corbett-Detig. Inferring multi-locus selection in admixed populations. PLOS Genetics, 19(11):e1011062, November 2023.

[16] Sofia G Seabra, Inês Fragata, Marta A Antunes, Gonçalo S Faria, Marta A Santos, Vitor C Sousa, Pedro Simoes, and Margarida Matos. Different Genomic Changes Underlie Adaptive Evolution in Populations of Contrasting History. Molecular Biology and Evolution, 35(3):549–563, March 2018.

[17] Pablo Orozco-terWengel, Martin Kapun, Viola Nolte, Robert Kofler, Thomas Flatt, and Christian Schlötterer. Adaptation of *Drosophila* to a novel laboratory environment reveals temporally heterogeneous trajectories of selected alleles: GENOMIC SIGNATURES OF ADAPTATION TO NEW ENVIRONMENT. Molecular Ecology, 21(20):4931–4941, October 2012.

[18] Simon K. G. Forsberg, Diogo Melo, Scott W. Wolf, Jennifer K. Grenier, Minjia Tang, Lucas P. Henry, Luisa F. Pallares, Andrew G. Clark, and Julien F. Ayroles. Longitudinal sequencing reveals polygenic and epistatic nature of genomic response to selection. Proceedings of the National Academy of Sciences, 122(25):e2410452122, June 2025.

[19] Claudia Ramirez-Lanzas, Marlies Dolezal, Sarah Signor, Christian Schlötterer, and Neda Barghi. Tracking polygenic adaptation: phenotypic stasis after rapid adaptation in large populations of Drosophila, June 2025. Pages: 2025.06.09.658643 Section: New Results.

[20] Katya Kosheleva and Michael M Desai. Recombination Alters the Dynamics of Adaptation on Standing Variation in Laboratory Yeast Populations. Molecular Biology and Evolution, 35(1):180–201, January 2018.

[21] Robert A Linder, Behzad Zabanavar, Arundhati Majumder, Hannah Chiao-Shyan Hoang, Vanessa Genesaret Delgado, Ryan Tran, Vy Thoai La, Simon William Leemans, and Anthony D Long. Adaptation in Outbred Sexual Yeast is Repeatable, Polygenic and Favors Rare Haplotypes. Molecular Biology and Evolution, 39(12):msac248, December 2022.

[22] Reid S. Brennan, James A. deMayo, Hans G. Dam, Michael B. Finiguerra, Hannes Baumann, and Melissa H. Pespeni. Loss of transcriptional plasticity but sustained adaptive capacity after adaptation to global change conditions in a marine copepod. Nature Communications, 13(1):1147, March 2022.

[23] Zhenyong Du, Johannes Wirtz, Qilin Li, Alexander Taylor, Lydia Larsen, Samuel Lu, David B. Stern, and Carol Eunmi Lee. Impacts of genome architecture on the repeatability of polygenic adaptation, March 2026.

[24] Christine H O’Connor, Kristin L Sikkink, Thomas C Nelson, Janna L Fierst, William A Cresko, and Patrick C Phillips. Complex pleiotropic genetic architecture of evolved heat stress and oxidative stress resistance in the nematode *Caenorhabditis remanei*. G3 Genes|Genomes|Genetics, 11(4):jkab045, April 2021.

[25] Molly K. Burke, Joseph P. Dunham, Parvin Shahrestani, Kevin R. Thornton, Michael R. Rose, and Anthony D. Long. Genome-wide analysis of a long-term evolution experiment with Drosophila. Nature, 467(7315):587–590, September 2010.

[26] Nelson E. Martins, Vítor G. Faria, Viola Nolte, Christian Schlötterer, Luis Teixeira, Élio Sucena, and Sara Magalhaes. Host adaptation to viruses relies on few genes with different cross-resistance properties. Proceedings of the National Academy of Sciences, 111(16):5938–5943, April 2014.

[27] John K Kelly and Kimberly A Hughes. Pervasive Linked Selection and Intermediate-Frequency Alleles Are Implicated in an Evolve-and-Resequencing Experiment of Drosophila simulans. Genetics, 211(3):943– 961, March 2019.

[28] Mark A. Phillips, Anthony D. Long, Zachary S. Greenspan, Lee F. Greer, Molly K. Burke, Bryant Villeponteau, Kennedy C. Matsagas, Cristina L. Rizza, Laurence D. Mueller, and Michael R. Rose. Genome-wide analysis of long-term evolutionary domestication in Drosophila melanogaster. Scientific Reports, 6(1):39281, December 2016.

[29] Claire Burny, Viola Nolte, Marlies Dolezal, and Christian Schlötterer. Highly Parallel Genomic Selection Response in Replicated Drosophila melanogaster Populations with Reduced Genetic Variation. Genome Biology and Evolution, 13(11):evab239, November 2021.

[30] David B. Stern, Nathan W. Anderson, Juanita A. Diaz, and Carol Eunmi Lee. Genome-wide signatures of synergistic epistasis during parallel adaptation in a Baltic Sea copepod. Nature Communications, 13(1):4024, July 2022.

[31] Kathrin A. Otte, Viola Nolte, François Mallard, and Christian Schlötterer. The genetic architecture of temperature adaptation is shaped by population ancestry and not by selection regime. Genome Biology, 22(1):211, July 2021.

[32] Alexandre Rêgo, Julian Baur, Camille Girard-Tercieux, Maria de la Paz Celorio-Mancera, Rike Stelkens, and David Berger. Repeatability of evolution and genomic predictions of temperature adaptation in seed beetles. Nature Ecology & Evolution, 9(6):1061–1074, June 2025.

[33] Nina Röder, Sara Kolbenschlag, Sebastian Pietz, Reid S. Brennan, Mirco Bundschuh, Markus Pfenninger, and Klaus Schwenk. Pollution-Driven Selection in a Non-Biting Midge: Genome-Wide Responses to Bacillus thuringiensis israelensis and Copper. Molecular Ecology, 35(3):e70263, 2026.

[34] P. J. Daborn, J. L. Yen, M. R. Bogwitz, G. Le Goff, E. Feil, S. Jeffers, N. Tijet, T. Perry, D. Heckel, P. Batterham, R. Feyereisen, T. G. Wilson, and R. H. ffrench Constant. A Single P450 Allele Associated with Insecticide Resistance in *Drosophila*. Science, 297(5590):2253–2256, September 2002.

[35] David Weetman, Sara N. Mitchell, Craig S. Wilding, Daniel P. Birks, Alexander E. Yawson, John Essandoh, Henry D. Mawejje, Luc S. Djogbenou, Keith Steen, Emily J. Rippon, Christopher S. Clarkson, Stuart G. Field, Daniel J. Rigden, and Martin J. Donnelly. Contemporary evolution of resistance at the major insecticide target site gene *Ace-1* by mutation and copy number variation in the malaria mosquito *Anopheles gambiae*. Molecular Ecology, 24(11):2656–2672, June 2015.

[36] Thomas L. Schmidt, Nancy M. Endersby-Harshman, Anthony R. J. Van Rooyen, Michelle Katusele, Rebecca Vinit, Leanne J. Robinson, Moses Laman, Stephan Karl, and Ary A. Hoffmann. Global, asynchronous partial sweeps at multiple insecticide resistance genes in Aedes mosquitoes. Nature Communications, 15(1):6251, July 2024.

[37] Li-Jun Cao, Jin-Cui Chen, Joshua A Thia, Thomas L Schmidt, Richard Ffrench-Constant, Lin-Xi Zhang, Yu Yang, Meng-Chu Yuan, Jia-Yue Zhang, Xiao-Yang Zhang, Qiong Yang, Ya-Jun Gong, Hu Li, Xuexin Chen, Ary A Hoffmann, and Shu-Jun Wei. Recurrent mutations drive the rapid evolution of pesticide resistance in the two-spotted spider mite Tetranychus urticae. eLife, 14:RP106288, August 2025.

[38] Talia Karasov, Philipp W. Messer, and Dmitri A. Petrov. Evidence that Adaptation in Drosophila Is Not Limited by Mutation at Single Sites. PLOS Genetics, 6(6):e1000924, June 2010.

[39] Remi N Ketchum, Daniel R Matute, and Daniel R Schrider. Soft Selective Sweeps Predominate in the Yellow Fever Mosquito *Aedes aegypti*. Molecular Biology and Evolution, 43(4):msag068, April 2026.

[40] Eric R. Lucas, Sanjay C. Nagi, Alexander Egyir-Yawson, John Essandoh, Samuel Dadzie, Joseph Chabi, Luc S. Djogbénou, Adandé A. Medjigbodo, Constant V. Edi, Guillaume K. Kétoh, Benjamin G. Koudou, Arjen E. Van’t Hof, Emily J. Rippon, Dimitra Pipini, Nicholas J. Harding, Naomi A. Dyer, Louise T. Cerdeira, Chris S. Clarkson, Dominic P. Kwiatkowski, Alistair Miles, Martin J. Donnelly, and David Weetman. Genome-wide association studies reveal novel loci associated with pyrethroid and organophosphate resistance in Anopheles gambiae and Anopheles coluzzii. Nature Communications, 14(1):4946, August 2023.

[41] Richard H. ffrench Constant. The Molecular Genetics of Insecticide Resistance. Genetics, 194(4):807–815, August 2013

[42] Nichola J. Hawkins, Chris Bass, Andrea Dixon, and Paul Neve. The evolutionary origins of pesticide resistance. Biological Reviews, 94(1):135–155, 2019. _eprint: https://onlinelibrary.wiley.com/doi/pdf/10.1111/brv.12440.

[43] Robert T. Good, Lydia Gramzow, Paul Battlay, Tamar Sztal, Philip Batterham, and Charles Robin. The Molecular Evolution of Cytochrome P450 Genes within and between Drosophila Species. Genome Biology and Evolution, 6(5):1118–1134, May 2014.

[44] István Ujváry. Pest Control Agents from Natural Products. In Hayes’ Handbook of Pesticide Toxicology, pages 119–229. Elsevier, 2010.

[45] P. Pramod Kumar, Saliya S. Bawani, Duraiswamy Usha Anandhi, and K.V. Harish Prashanth. Rotenone mediated developmental toxicity in Drosophila melanogaster. Environmental Toxicology and Pharmacology, 93:103892, July 2022.

[46] Leah J. Darwin, Faye A. Lemieux, Rebecca Z. Bachtel, Jack H. Blocker, Camille P. Brown, Alexander D. Griffin, Jacob D. Lerman, Olivia C. Maule, Yevgeniy Raynes, and David M. Rand. Phenotypic variation in Drosophila complex traits is influenced more by genotype and environmental interactions than by mitonu-clear coevolutionary history. Nature Communications, November 2026.

[47] R. Axel W. Wiberg, Oscar E. Gaggiotti, Michael B. Morrissey, and Michael G. Ritchie. Identifying consistent allele frequency differences in studies of stratified populations. Methods in Ecology and Evolution, 8(12):1899–1909, December 2017.

[48] James R. Whiting, Josephine R. Paris, Mijke J. van der Zee, and Bonnie A. Fraser. AF-vapeR: A multivariate genome scan for detecting parallel evolution using allele frequency change vectors. Methods in Ecology and Evolution, 13(10):2167–2180, 2022. _eprint: https://besjournals.onlinelibrary.wiley.com/doi/pdf/10.1111/2041-210X.13952.

[49] Han Li and Peter Ralph. Local PCA Shows How the Effect of Population Structure Differs Along the Genome. Genetics, 211(1):289–304, January 2019.

[50] Mark A. Hanson, Hannah E. Westlake, Philippe Bulet, and Bruno Lemaitre. The Antimicrobial and Host Defense Peptides of Drosophila melanogaster. Annual Review of Microbiology, 79(1):335–360, October 2025.

[51] Benoit Nabholz, Hans Ellegren, and Jochen B.W. Wolf. High Levels of Gene Expression Explain the Strong Evolutionary Constraint of Mitochondrial Protein-Coding Genes. Molecular Biology and Evolution, 30(2):272–284, February 2013.

[52] Russell B. Corbett-Detig, Daniel L. Hartl, and Timothy B. Sackton. Natural Selection Constrains Neutral Diversity across A Wide Range of Species. PLOS Biology, 13(4):e1002112, April 2015.

[53] Justin B. Lack, Jeremy D. Lange, Alison D. Tang, Russell B. Corbett-Detig, and John E. Pool. A Thousand Fly Genomes: An Expanded Drosophila Genome Nexus. Molecular Biology and Evolution, 33(12):3308– 3313, December 2016.

[54] Wolfgang Stephan. Selective Sweeps. Genetics, 211(1):5–13, January 2019.

[55] J. A. Sved. Linkage disequilibrium and homozygosity of chromosome segments in finite populations. Theoretical Population Biology, 2(2):125–141, June 1971.

[56] Elizabeth G. Atkinson, Adam X. Maihofer, Masahiro Kanai, Alicia R. Martin, Konrad J. Karczewski, Marcos L. Santoro, Jacob C. Ulirsch, Yoichiro Kamatani, Yukinori Okada, Hilary K. Finucane, Karestan C. Koenen, Caroline M. Nievergelt, Mark J. Daly, and Benjamin M. Neale. Tractor uses local ancestry to enable the inclusion of admixed individuals in GWAS and to boost power. Nature Genetics, 53(2):195–204, February 2021. Number: 2.

[57] Taotao Tan and Elizabeth G. Atkinson. Strategies for the Genomic Analysis of Admixed Populations. Annual Review of Biomedical Data Science, 6(1):105–127, August 2023.

[58] Jennifer K Grenier, J Roman Arguello, Margarida Cardoso Moreira, Srikanth Gottipati, Jaaved Mohammed, Sean R Hackett, Rachel Boughton, Anthony J Greenberg, and Andrew G Clark. Global Diversity Lines–A Five-Continent Reference Panel of Sequenced Drosophila melanogaster Strains. G3 Genes|Genomes|Genetics, 5(4):593–603, April 2015.

[59] J. William O. Ballard. Comparative Genomics of Mitochondrial DNA in Drosophila simulans. Journal of Molecular Evolution, 51(1):64–75, July 2000.

[60] Kristi L. Montooth, Colin D. Meiklejohn, Dawn N. Abt, and David M. Rand. Mitochondrial-nuclear epistasis affects fitness within species but does not contribute to fixed incompatibilities between species of Drosophila. Evolution; International Journal of Organic Evolution, 64(12):3364–3379, December 2010.

[61] Li Ma, Andrew G. Clark, and Alon Keinan. Gene-Based Testing of Interactions in Association Studies of Quantitative Traits. PLOS Genetics, 9(2):e1003321, February 2013.

[62] Adam N. Spierer, Denise Yoon, Chen-Tseh Zhu, and David M. Rand. FreeClimber: automated quantification of climbing performance in Drosophila. Journal of Experimental Biology, 224(2):jeb229377, January 2021.

[63] Josep M. Comeron, Ramesh Ratnappan, and Samuel Bailin. The Many Landscapes of Recombination in Drosophila melanogaster. PLOS Genetics, 8(10):e1002905, October 2012.

[64] Sylwester Chyb and Nicolas Gompel. Wild-type morphology. In Sylwester Chyb and Nicolas Gompel, editors, Atlas of Drosophila Morphology, pages 1–23. Academic Press, San Diego, January 2013.

[65] Martin Kapun, Maite G Barrón, Fabian Staubach, Darren J Obbard, R Axel W Wiberg, Jorge Vieira, Clément Goubert, Omar Rota-Stabelli, Maaria Kankare, María Bogaerts-Márquez, Annabelle Haudry, Lena Waidele, Iryna Kozeretska, Elena G Pasyukova, Volker Loeschcke, Marta Pascual, Cristina P Vieira, Svitlana Serga, Catherine Montchamp-Moreau, Jessica Abbott, Patricia Gibert, Damiano Porcelli, Nico Posnien, Alejandro Sánchez-Gracia, Sonja Grath, Élio Sucena, Alan O Bergland, Maria Pilar Garcia Guerreiro, Banu Sebnem Onder, Eliza Argyridou, Lain Guio, Mads Fristrup Schou, Bart Deplancke, Cristina Vieira, Michael G Ritchie, Bas J Zwaan, Eran Tauber, Dorcas J Orengo, Eva Puerma, Montserrat Aguadé, Paul Schmidt, John Parsch, Andrea J Betancourt, Thomas Flatt, and Josefa González. Genomic Analysis of European Drosophila melanogaster Populations Reveals Longitudinal Structure, Continent-Wide Selection, and Previously Unknown DNA Viruses. Molecular Biology and Evolution, 37(9):2661–2678, September 2020.

[66] François Mallard, Viola Nolte, Ray Tobler, Martin Kapun, and Christian Schlötterer. A simple genetic basis of adaptation to a novel thermal environment results in complex metabolic rewiring in Drosophila. Genome Biology, 19(1):119, August 2018.

[67] Heng Li and Richard Durbin. Fast and accurate short read alignment with Burrows–Wheeler transform. Bioinformatics, 25(14):1754–1760, July 2009.

[68] Robert Kofler, Ram Vinay Pandey, and Christian Schlötterer. PoPoolation2: identifying differentiation between populations using sequencing of pooled DNA samples (Pool-Seq). Bioinformatics, 27(24):3435– 3436, December 2011.

[69] Yiguan. Yiguan/popoolation2helper, May 2023. original-date: 2020-01-10T10:54:43Z.

[70] Wen Huang, Andreas Massouras, Yutaka Inoue, Jason Peiffer, Miquel Ràmia, Aaron M. Tarone, Lavanya Turlapati, Thomas Zichner, Dianhui Zhu, Richard F. Lyman, Michael M. Magwire, Kerstin Blankenburg, Mary Anna Carbone, Kyle Chang, Lisa L. Ellis, Sonia Fernandez, Yi Han, Gareth Highnam, Carl E. Hjelmen, John R. Jack, Mehwish Javaid, Joy Jayaseelan, Divya Kalra, Sandy Lee, Lora Lewis, Mala Munidasa, Fiona Ongeri, Shohba Patel, Lora Perales, Agapito Perez, LingLing Pu, Stephanie M. Rollmann, Robert Ruth, Nehad Saada, Crystal Warner, Aneisa Williams, Yuan-Qing Wu, Akihiko Yamamoto, Yiqing Zhang, Yiming Zhu, Robert R. H. Anholt, Jan O. Korbel, David Mittelman, Donna M. Muzny, Richard A. Gibbs, Antonio Barbadilla, J. Spencer Johnston, Eric A. Stone, Stephen Richards, Bart Deplancke, and Trudy F. C. Mackay. Natural variation in genome architecture among 205 Drosophila melanogaster Genetic Reference Panel lines. Genome Research, 24(7):1193–1208, July 2014.

[71] Geraldine A. Van der Auwera, Mauricio O. Carneiro, Christopher Hartl, Ryan Poplin, Guillermo Del Angel, Ami Levy-Moonshine, Tadeusz Jordan, Khalid Shakir, David Roazen, Joel Thibault, Eric Banks, Kiran V. Garimella, David Altshuler, Stacey Gabriel, and Mark A. DePristo. From FastQ data to high confidence variant calls: the Genome Analysis Toolkit best practices pipeline. Current Protocols in Bioinformatics, 43(1110):11.10.1–11.10.33, 2013.

[72] Robert A Linder, Arundhati Majumder, Mahul Chakraborty, and Anthony Long. Two Synthetic 18-Way Outcrossed Populations of Diploid Budding Yeast with Utility for Complex Trait Dissection. Genetics, 215(2):323–342, June 2020.

