## Supplement for "Contingency, parallelism, and polygenic adaptation underlie insecticide resistance in laboratory *Drosophila* populations"

#### Figures

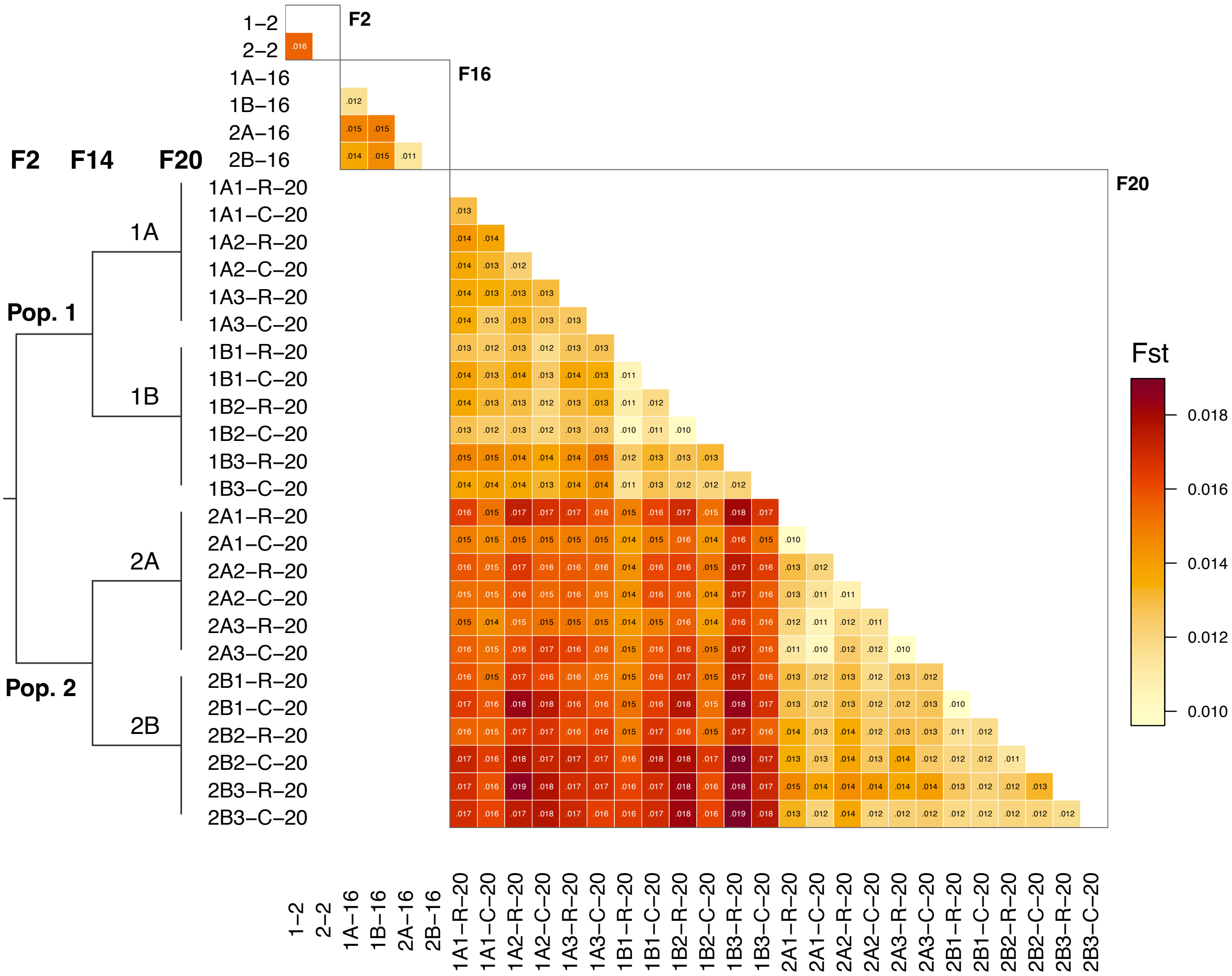


**Figure S1: Pairwise $F_{ST}$ of populations before selection.** The heatmap shows genome-wide $F_{ST}$ values (label and color) between all pairwise combinations of populations within a generation preceding rotenone selection. Populations are ordered by their history following the initial split into populations Pop. 1 and Pop. 2. Populations are accordingly labeled by their history, treatment imposed at the following generation (F20 only, C/R for Control/Rotenone), and generation separated by a hyphen. See Figure 1 for a description of population splits and history labels.

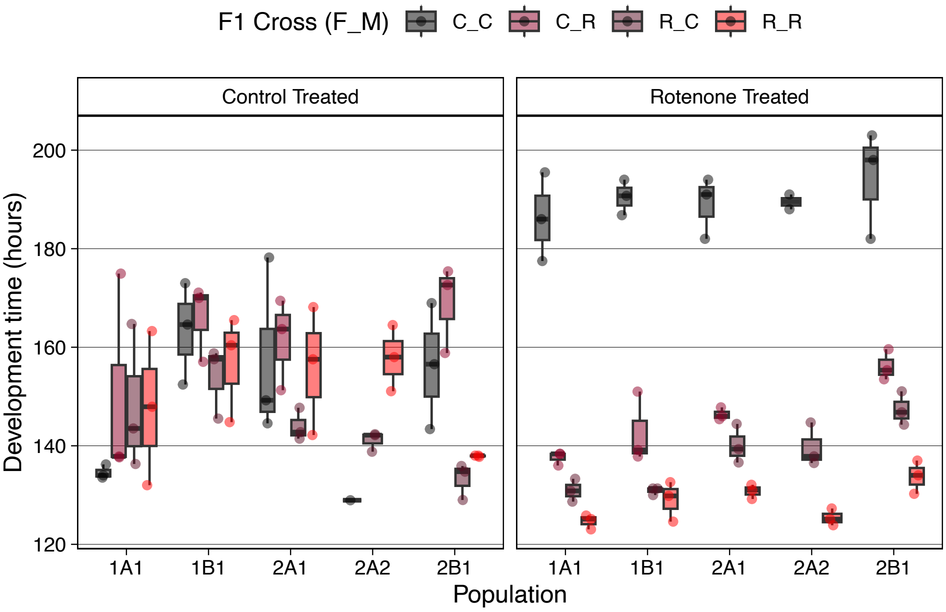


**Figure S2: Development time phenotype for F1 crosses between resistant and sensitive individuals.** Five control/rotenone paired population lineages were sampled and are plotted here. Each group of box plots are the phenotypes of the offspring from F1 crosses from within a population. The color gives the direction and genotypes of each cross. The C_C cross was between control-evolved males and females. The C_R cross was between control females and rotenone-evolved males and the reciprocal R_C cross was between rotenone-evolved females and control-evolved males. The R_R cross was between rotenone-evolved females and males. The “Control Treated” subpanel refers to offspring exposed to the control assay environment and the “Rotenone Treated” subpanel refers to offspring exposed to the rotenone assay environment. Each group of box plots are in the same order from left to right as listed in the legend.

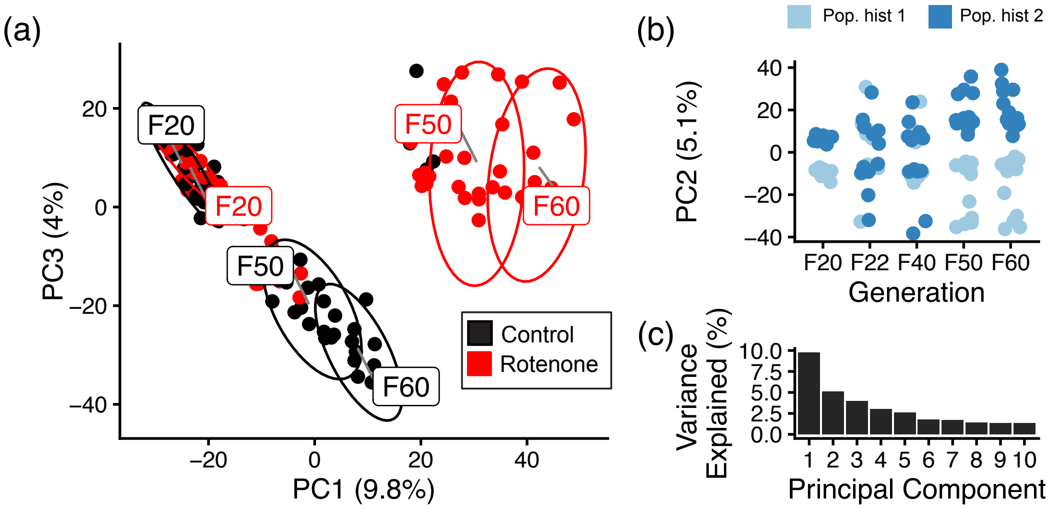


**Figure S3: Genome wide PCA of allele frequencies.** **(a)** Later generations (F50, F60) separate from initial generation at the start of rotenone selection experiment (F20) along PC1 shown by 95% statistical ellipses. PC3 separates the rotenone from the control populations at later generations (F50, F60). F22 and F40 were sequenced and plotted but the statistical ellipses are not shown as points sit non-uniformly between early and late generations. **(b)** PC2 separates the two population histories over the sequenced generations shown on the x-axis. **(c)** Scree plot of variance explained by PCs 1-10.

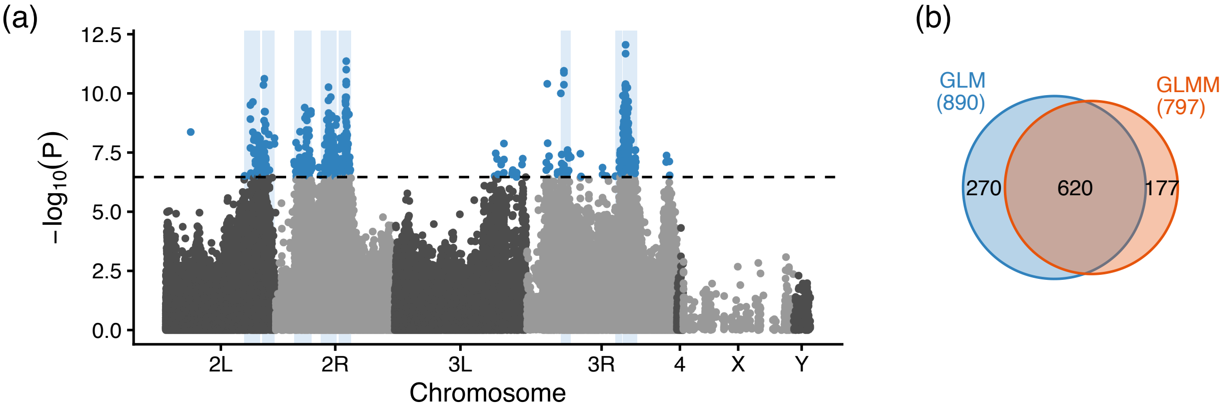


**Figure S4: GLMM test and comparison to GLM. (a)** Manhattan plot of time-by-treatment interaction effect from the GLMM model. Highlighted SNPs are significant at the Bonferroni correction threshold (dashed line). Highlighted regions reflect clustered regions of significant SNPs ($<$4 kb, $>$5 SNPs). **(b)** Overlap of significant SNPs between the GLM and GLMM models for the same time-by-treatment interaction effect at the same correction threshold. Total SNPs are given under the test name.

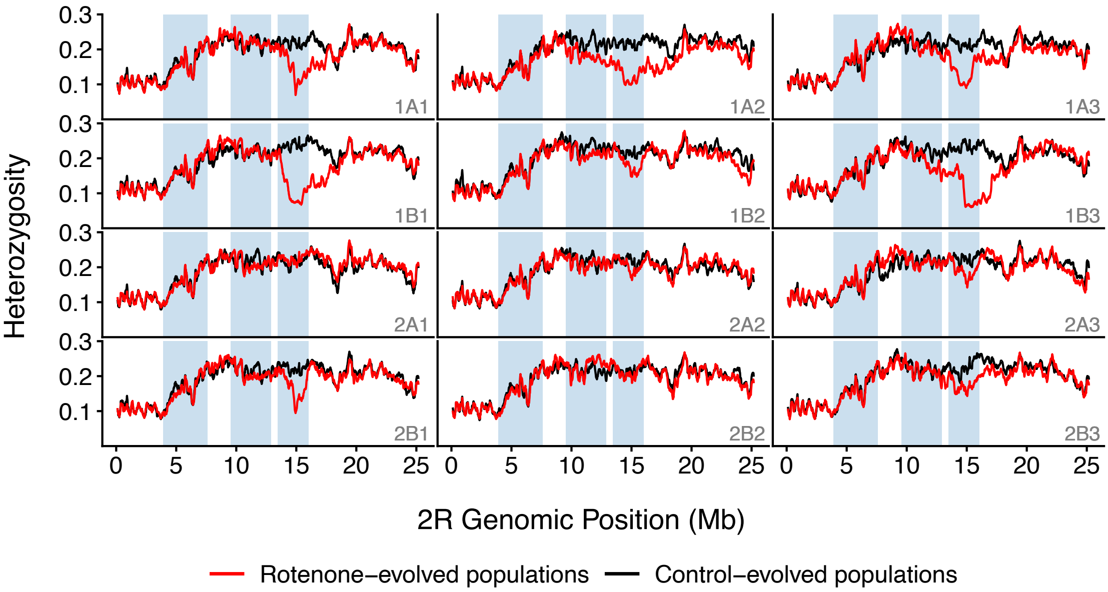


**Figure S5: Heterozygosity estimation for chromosome arm 2R**. Heterozygosity was estimated in genomic sliding window (200 kb width, 20 kb step size) across chromosome 2R for all populations. Positions highlighted by blue bars correspond to regions identified by clustering physically adjacent significant SNPs per the GLM/$F$-test; for each region, only the position of the SNP with the smallest $p$-value is highlighted. Each population is named corresponding to its history with populations starting with 1 descending from history 1 and 2 from history 2. Black and red lines represent the paired control-evolved and rotenone-evolved populations.

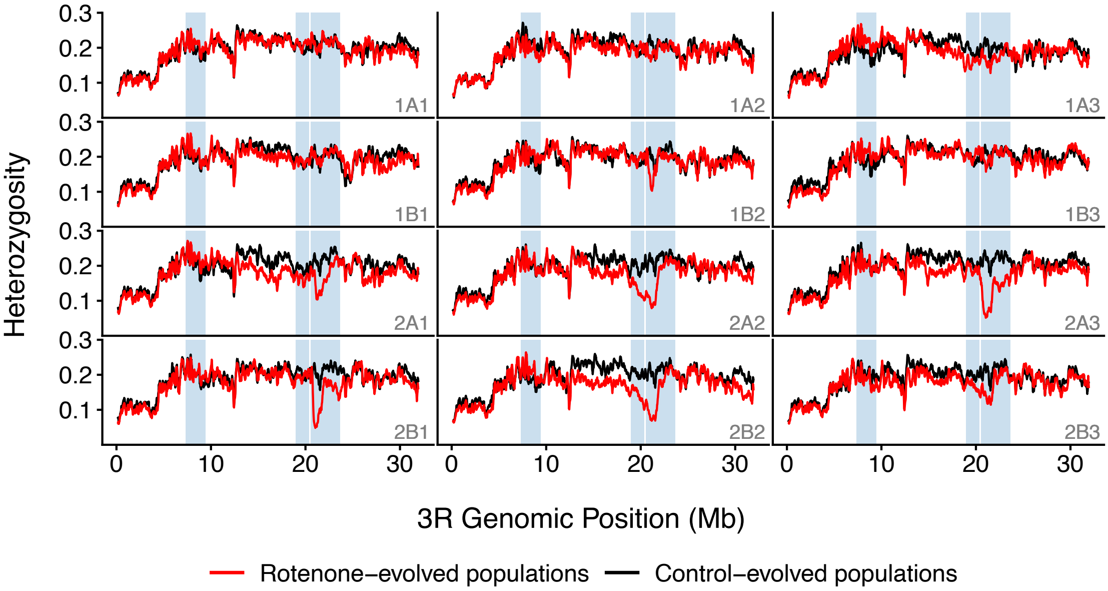


**Figure S6: Heterozygosity estimation for chromosome arm 3R**. Heterozygosity was estimated in genomic sliding window (200 kb width, 20 kb step size) across chromosome 3R for all populations. Positions highlighted by blue bars correspond to regions identified by clustering physically adjacent significant SNPs per the GLM/$F$-test; for each region, only the position of the SNP with the smallest $p$-value is highlighted. Each population is named corresponding to its history with populations starting with 1 descending from history 1 and 2 from history 2. Black and red lines represent the paired control-evolved and rotenone-evolved populations.

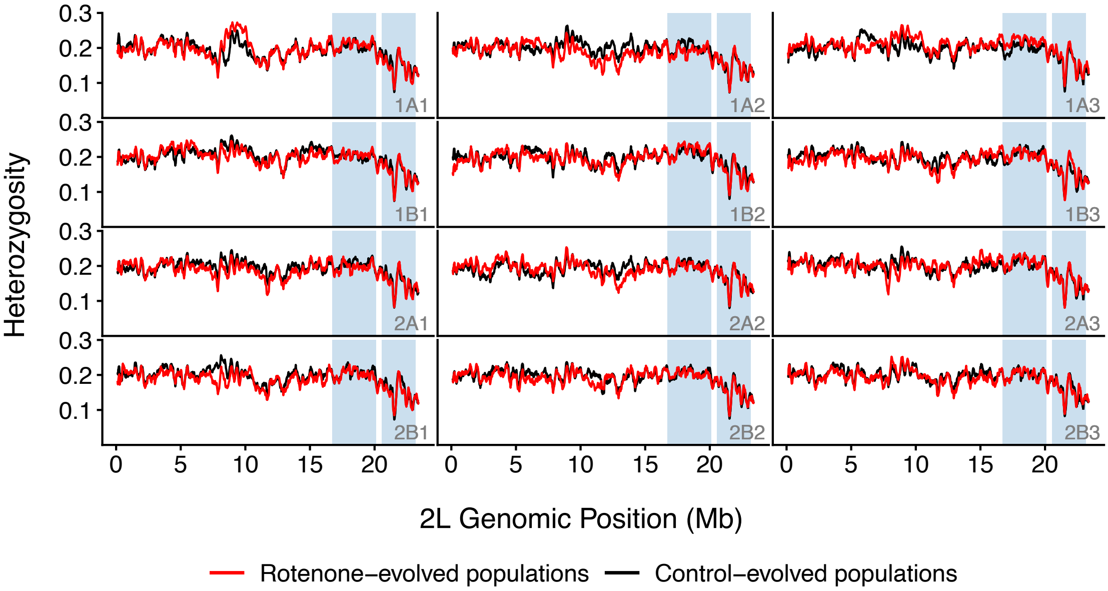


**Figure S7: Heterozygosity estimation for chromosome arm 2L**. Heterozygosity was estimated in genomic sliding window (200 kb width, 20 kb step size) across chromosome 2L for all populations. Positions highlighted by blue bars correspond to regions identified by clustering physically adjacent significant SNPs per the GLM/$F$-test; for each region, only the position of the SNP with the smallest $p$-value is highlighted. Each population is named corresponding to its history with populations starting with 1 descending from history 1 and 2 from history 2. Black and red lines represent the paired control-evolved and rotenone-evolved populations.

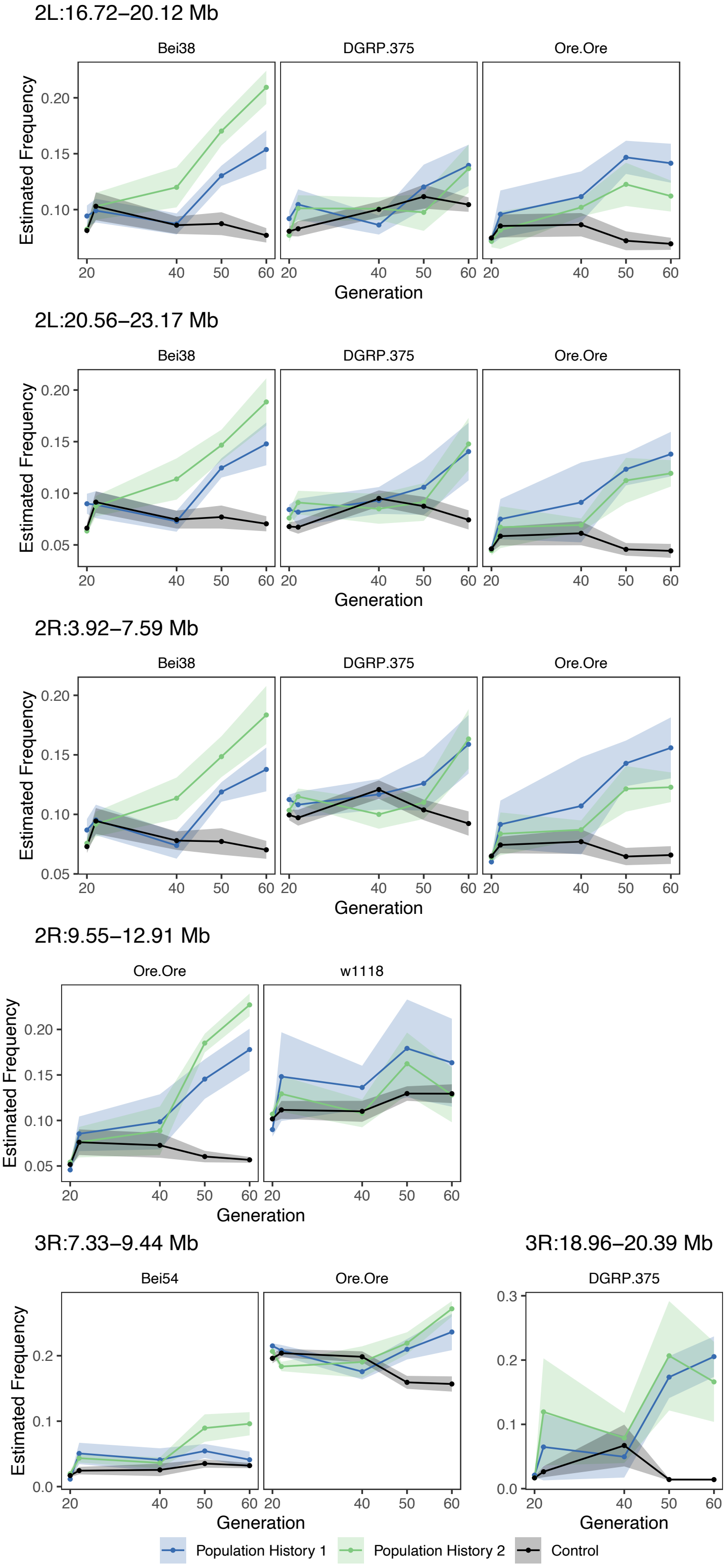


**Figure S8: Founder trajectories of regions with parallel evolution or non-significant multi-parallelism.** Each line plot shows how the estimated founder genotype frequencies changed over the selection experiment. The plotted founders were restricted to those that increased in frequencies on average by at least 0.05. Rotenone populations are grouped by history and the surrounding area gives the standard error associated with the 6 replicates within history. The control populations are averaged across histories as the test used to identify regions of interest tested for changes not also in the control populations. Regions of interest are given by larger panel labels and founder line names are given by smaller panel names.

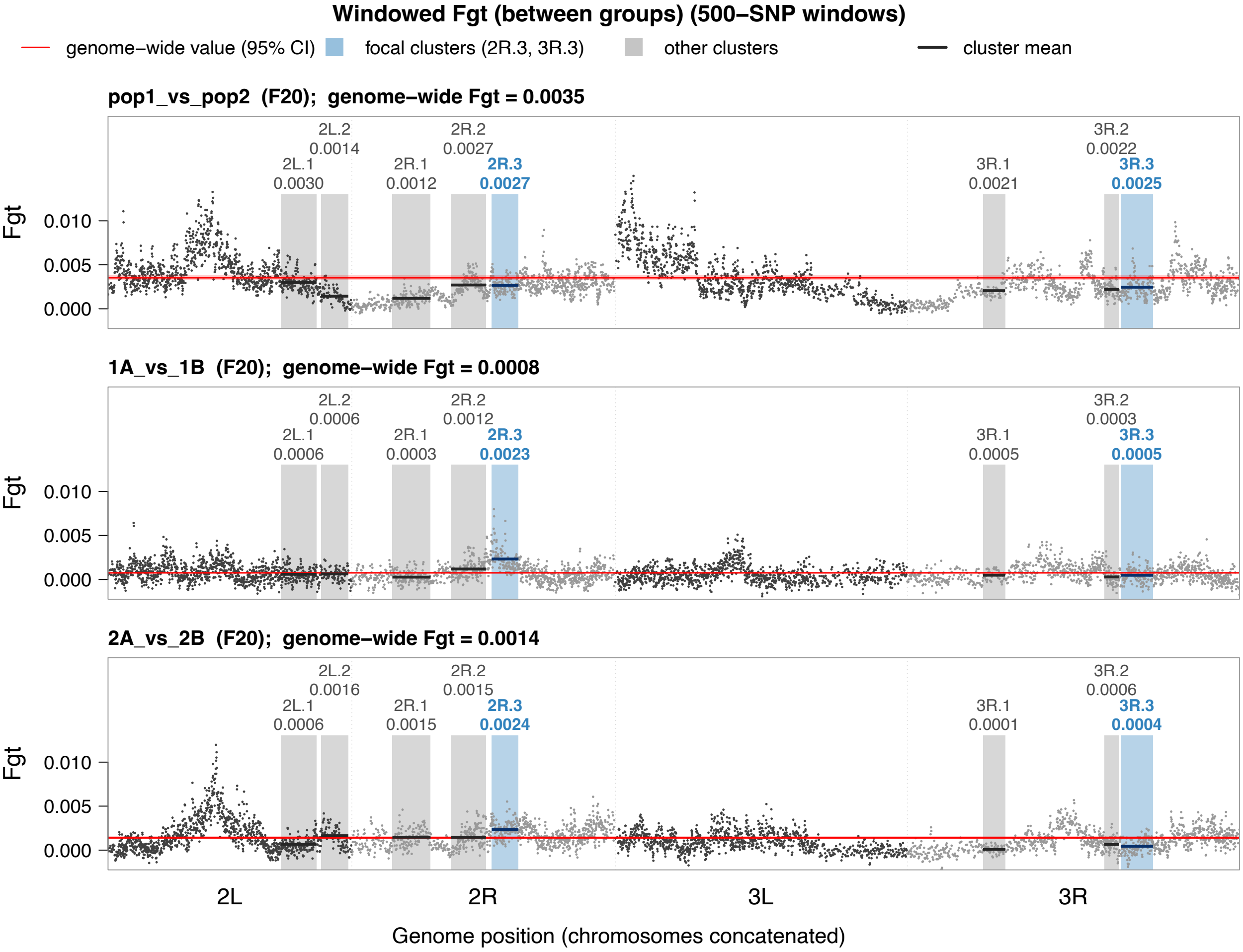


**Figure S9: Windowed $F_{GT}$ statistics of populations at F20.** Each point represents a 500-SNP window where hierarchical $F_{ST}$ was calculated for F20 populations. This plot only shows the between group component $F_{GT}$ for comparisons of population splits between Pop 1. and Pop 2. and for the F14 split into 1A vs. 1B and 2A vs. 2B. The red line gives the genome-wide value of $F_{GT}$. Blue highlighted areas are regions where we observed selective responses associated with population history. Grey highlighted regions showed selective responses, but were not necessarily associated with history. The window average for each region is given above the associated region.

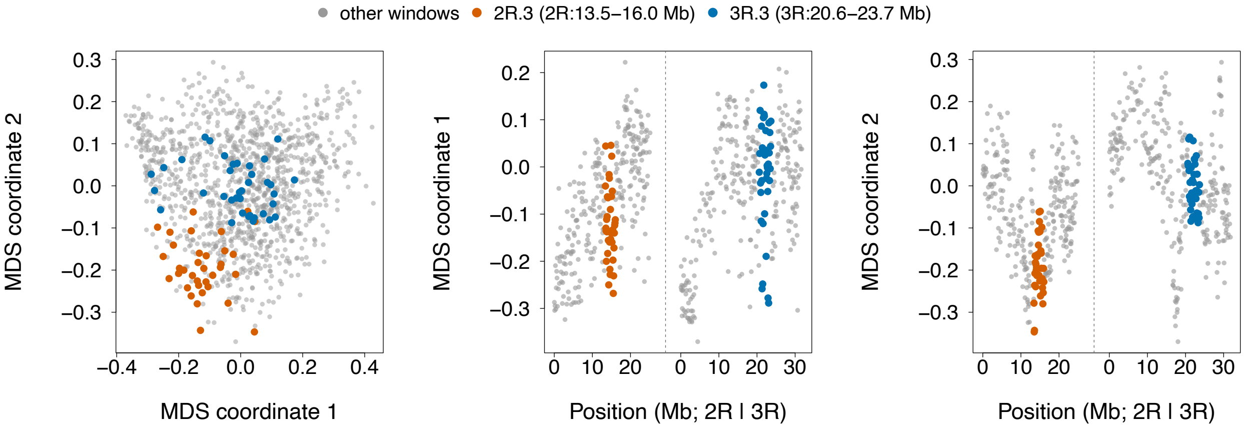


**Figure S10: Local PCA of populations at F20.** Each point is a 500-SNP genomic window that has projected into PC space. The first subplot shows all genomic windows in MDS space with windows that overlap regions that showed historically contingent responses 2R:13.5–16.0 highlighted in orange and 3R:20.6–23.7 highlighted in blue. Points in the corners of the MDS plot indicate population structure. The other two subplots show MDS1 and MDS2 over continuous genomic positions on chromosome arms 2R and 3R with the same windows highlighted.

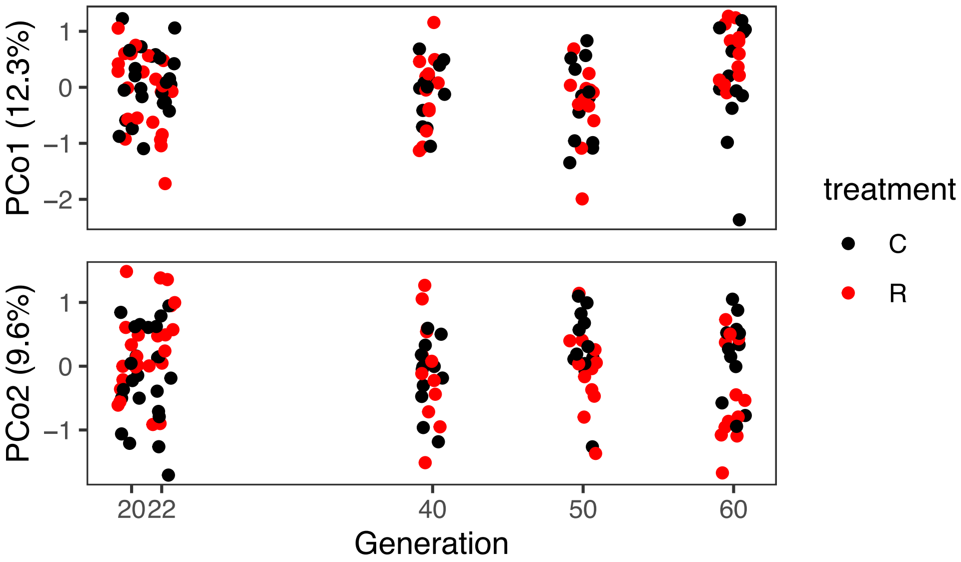


**Figure S11: PCoA of mitochondrial haplotype frequencies.** Principal coordinates analysis (PCoA) on CLR-transformed Euclidean distance matrix of mitochondrial haplotype frequencies over generation time. The top panel shows the first principal coordinate PCo1 and the bottom panel shows the second principal coordinate PCo2.

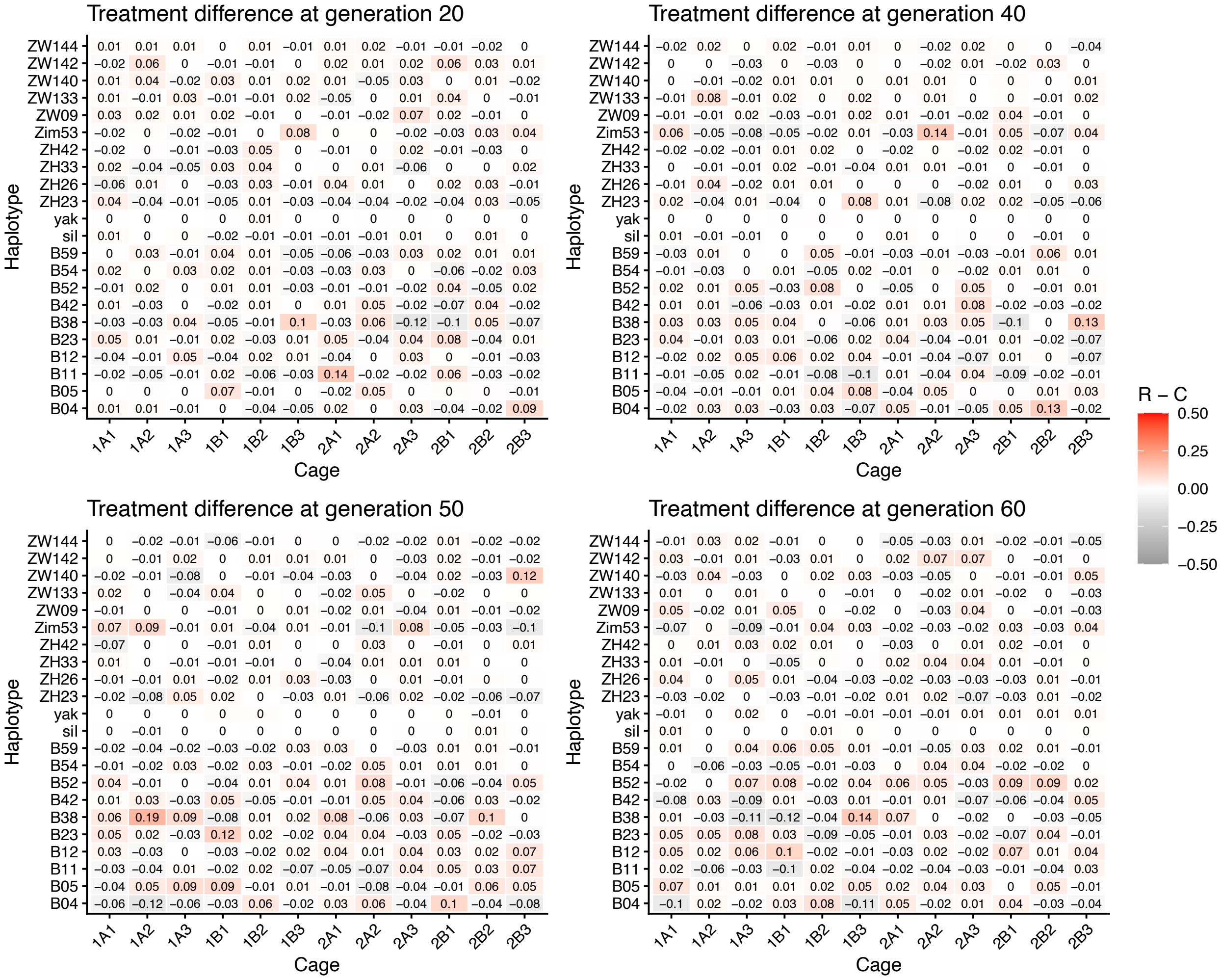


**Figure S12: Mitochondrial haplotype differences between population treatments.** Heat maps show estimated mitochondrial haplotype differences between control-evolved and rotenone-evolved populations. Each population “Cage" is given on the x-axis and referred to with its respective population ID and each haplotype is given on the y-axis. Haplotypes that are prefixed by “ZW" or “ZH" are of Zimbabwe origin, “B" of Beijing origin and yak from *D. yakuba* and sil from *D. simulans*. Each panel gives the differences at each generation, F20, F40, F50, and F60 showing how the composition changes over time in response to selection. More red colored boxes indicate greater frequencies of that haplotype in rotenone-evolved populations.

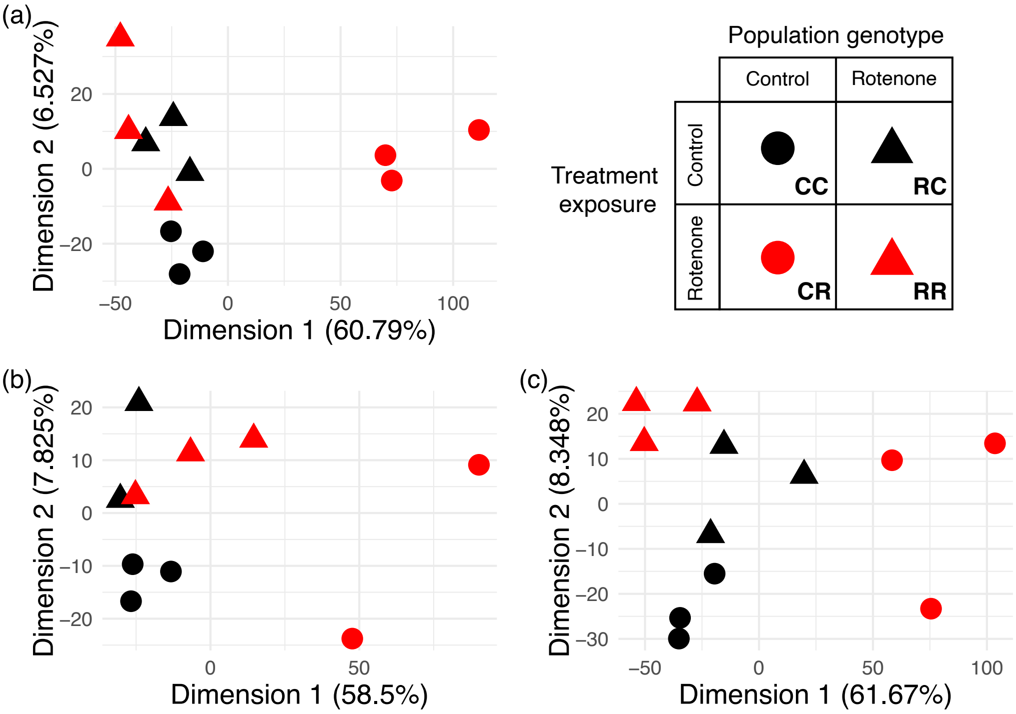


**Figure S13: Transcriptome-wide MDS.** Transcriptome-wide multidimensional scaling (MDS) of the three population pairs sequenced. The subplots show each population: **(a)** 1A3, **(b)** 2A2, and **(c)** 2A3. Outliers have been excluded from the visualization. The selection regime, “Population genotype" is indicated by shape, with circles representing the control-evolved populations and triangles the rotenone-evolved populations. Further, adults from each population genotype were exposed to both rotenone and control assay environments, “Treatment exposure”, prior to sequencing and is differentiated by color where control is black and rotenone is red. Control-evolved populations on the control assay environment are black circles, control-evolved populations on the rotenone assay environment are red circles, rotenone-evolved populations on the rotenone assay-environment are red triangles, and rotenone-evolved populations on the control assay environment are black triangles.

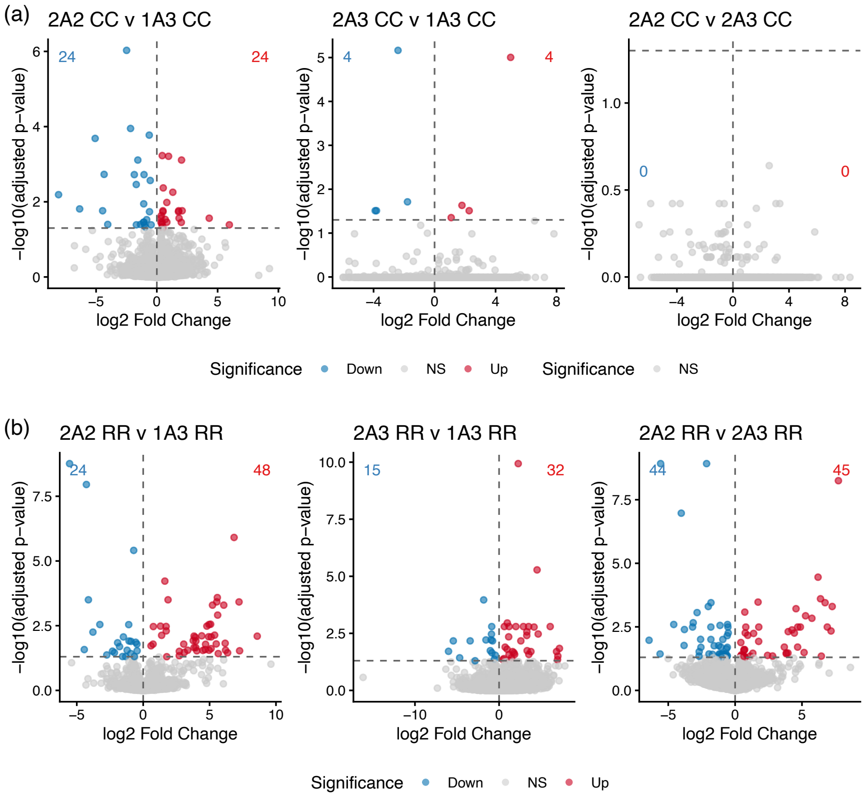


**Figure S14: DEGs between populations in the same selection environment.** Volcano plots showing differentially expressed genes (DEGs) between **(a)** control-evolved populations exposed to the control assay environment (CC) and **(b)** rotenone-evolved populations exposed to the rotenone assay environment. The title of each plot gives the two populations that are being compared. $p$-values have been Bonferroni corrected with $\alpha = 0.05$. Numbers give counts of down-regulated and up-regulated DEGs, respectively.

### Tables

**Table S1: Hierarchical $F$-statistics for starting populations.** Hierarchical $F$-statistics from pooled sequencing at generation F20: $F_{ST}$ (total), $F_{SG}$ (among pools within groups) and $F_{GT}$ (between groups), genome-wide estimate with block-jackknife 95% confidence interval in brackets. Groups are defined by their common ancestor in the Comparison column.

| Comparison | Groups | Pools | $F_{ST}$ | $F_{SG}$ | $F_{GT}$ |
|---|---:|---:|:---:|:---:|:---:|
| Pop. 1 vs. Pop. 2 | 2 | 24 | 0.016 [0.016, 0.016] | 0.012 [0.012, 0.013] | 0.0035 [0.0033, 0.0038] |
| 1A vs. 1B | 2 | 12 | 0.013 [0.013, 0.013] | 0.012 [0.012, 0.012] | $7.5 \times 10^{-4}$ [$6.6 \times 10^{-4}$, $8.6 \times 10^{-4}$] |
| 2A vs. 2B | 2 | 12 | 0.013 [0.013, 0.013] | 0.011 [0.011, 0.012] | 0.0014 [0.0012, 0.0015] |

**Table S2: Estimated marginal means for development time, pooled across generations.** The upper rows give estimates for each population selective regime (population, control/rotenone: C/R) stratified by assay environment (population, control/rotenone: C/R). The lower rows give estimates for each population selective regime (population, control/rotenone: C/R) stratified by assay environment (population, control/rotenone: C/R) and population history (history).

| Treatment | environment | history | emmean | SE | df | lower.CL | upper.CL |
|---|---:|---:|---:|---:|---:|---:|---:|
| C | C | NA | 118.308 | 0.743 | 81.410 | 116.831 | 119.786 |
| R | C | NA | 186.337 | 0.743 | 81.410 | 184.860 | 187.814 |
| C | R | NA | 119.881 | 0.748 | 82.945 | 118.394 | 121.368 |
| R | R | NA | 129.582 | 0.748 | 82.945 | 128.095 | 131.068 |
| C | C | 1 | 118.364 | 0.908 | 80.970 | 116.556 | 120.171 |
| R | C | 1 | 185.946 | 0.908 | 80.970 | 184.139 | 187.753 |
| C | R | 1 | 119.936 | 0.908 | 80.847 | 118.130 | 121.743 |
| R | R | 1 | 129.190 | 0.908 | 80.847 | 127.384 | 130.997 |
| C | C | 2 | 118.253 | 0.908 | 80.970 | 116.446 | 120.060 |
| R | C | 2 | 186.728 | 0.908 | 80.970 | 184.921 | 188.536 |
| C | R | 2 | 119.826 | 0.917 | 83.137 | 118.002 | 121.649 |
| R | R | 2 | 129.973 | 0.917 | 83.137 | 128.149 | 131.796 |

**Table S3: ANOVA results for linear mixed model of development time across all populations.** The results of an $F$-test for the effect of each term is given.

| Term | Sum Sq | Mean Sq | NumDF | DenDF | F value | Pr(>F) |
|---|---:|---:|---:|---:|---:|---:|
| history | 3.293 | 3.293 | 1 | 47.9 | 0.135 | 7.15e-01 |
| gen | 3271.331 | 3271.331 | 1 | 47.9 | 133.974 | 1.77e-15 |
| treatment | 134591.088 | 134591.088 | 1 | 329.9 | 5512.043 | 5.65e-208 |
| environment | 22230.615 | 22230.615 | 1 | 47.9 | 910.432 | 8.23e-33 |
| history:gen | 16.724 | 16.724 | 1 | 47.9 | 0.685 | 4.12e-01 |
| gen:treatment | 9799.902 | 9799.902 | 1 | 329.9 | 401.345 | 5.62e-59 |
| gen:environment | 2424.870 | 2424.870 | 1 | 47.9 | 99.308 | 2.92e-13 |
| history:treatment | 18.836 | 18.836 | 1 | 329.9 | 0.771 | 3.80e-01 |
| treatment:environment | 75788.556 | 75788.556 | 1 | 329.9 | 3103.844 | 6.83e-170 |
| gen:treatment:environment | 7047.081 | 7047.081 | 1 | 329.9 | 288.606 | 6.03e-47 |

**Table S4: Pairwise estimated marginal mean contrasts for development time across all populations.** The given $p$-values are Bonferroni adjusted for 6 tests. The contrasts between early generations ($\geq$F50, F5*) and later generations ($\geq$F70, F7*) and their population selective regime (control/rotenone, C/R) are stratified by assay environment (environment: control/rotenone, C/R) and population history.

| contrast | environment | history | estimate | SE | df | $t$-ratio | $p$-value |
|---|---|---|---|---|---|---|---|
| (C F5*) - (R F5*) | C | 1 | -48.202 | 1.271 | 329.939 | -37.928 | 1.50e-121 |
| (C F5*) - (C F7*) | C | 1 | 0.440 | 1.744 | 69.563 | 0.252 | 1.00e+00 |
| (C F5*) - (R F7*) | C | 1 | -86.522 | 1.817 | 80.970 | -47.626 | 3.30e-60 |
| (R F5*) - (C F7*) | C | 1 | 48.642 | 1.817 | 80.970 | 26.775 | 3.32e-41 |
| (R F5*) - (R F7*) | C | 1 | -38.320 | 1.744 | 69.563 | -21.972 | 3.08e-32 |
| (C F7*) - (R F7*) | C | 1 | -86.962 | 1.036 | 329.939 | -83.971 | 5.94e-224 |
| (C F5*) - (R F5*) | C | 2 | -49.095 | 1.271 | 329.939 | -38.631 | 1.06e-123 |
| (C F5*) - (C F7*) | C | 2 | -1.073 | 1.744 | 69.563 | -0.615 | 1.00e+00 |
| (C F5*) - (R F7*) | C | 2 | -88.929 | 1.817 | 80.970 | -48.951 | 3.85e-61 |
| (R F5*) - (C F7*) | C | 2 | 48.022 | 1.817 | 80.970 | 26.434 | 8.44e-41 |
| (R F5*) - (R F7*) | C | 2 | -39.834 | 1.744 | 69.563 | -22.840 | 2.88e-33 |
| (C F7*) - (R F7*) | C | 2 | -87.856 | 1.036 | 329.939 | -84.833 | 2.37e-225 |
| (C F5*) - (R F5*) | R | 1 | -7.660 | 1.271 | 329.939 | -6.027 | 2.68e-08 |
| (C F5*) - (C F7*) | R | 1 | 0.879 | 1.747 | 70.033 | 0.503 | 1.00e+00 |
| (C F5*) - (R F7*) | R | 1 | -9.969 | 1.816 | 80.847 | -5.490 | 2.71e-06 |
| (R F5*) - (C F7*) | R | 1 | 8.539 | 1.816 | 80.847 | 4.702 | 6.27e-05 |
| (R F5*) - (R F7*) | R | 1 | -2.309 | 1.747 | 70.033 | -1.322 | 1.00e+00 |
| (C F7*) - (R F7*) | R | 1 | -10.848 | 1.043 | 329.939 | -10.396 | 2.63e-21 |
| (C F5*) - (R F5*) | R | 2 | -8.553 | 1.271 | 329.939 | -6.730 | 4.51e-10 |
| (C F5*) - (C F7*) | R | 2 | -0.634 | 1.758 | 71.096 | -0.361 | 1.00e+00 |
| (C F5*) - (R F7*) | R | 2 | -12.376 | 1.834 | 83.137 | -6.749 | 1.12e-08 |
| (R F5*) - (C F7*) | R | 2 | 7.919 | 1.834 | 83.137 | 4.318 | 2.59e-04 |
| (R F5*) - (R F7*) | R | 2 | -3.823 | 1.758 | 71.096 | -2.174 | 1.98e-01 |
| (C F7*) - (R F7*) | R | 2 | -11.741 | 1.069 | 329.939 | -10.981 | 2.43e-23 |

**Table S5: ANOVA results for linear mixed model of F1 cross development time.** The results of an $F$-test of the effect of each term is given.

| Term | Sum Sq | Mean Sq | NumDF | DenDF | F value | Pr(>F) |
|---|---|---|---|---|---|---|
| cross | 16778.56 | 5592.852 | 3 | 100.1 | 59.167 | $<$0.0001 |
| treatment | 58.13 | 58.130 | 1 | 99.3 | 0.615 | 0.435 |
| cross:treatment | 15771.54 | 5257.181 | 3 | 99.3 | 55.616 | $<$0.0001 |

**Table S6: Pairwise estimated marginal mean contrasts for F1 cross development time.** $P$-values are Bonferroni adjusted for 6 tests. Contrasts are made between different directions of the cross that refers to the female×male parent selective regime (control/rotenone: C/R), stratified by the assay environment (environment, control/rotenone:C/R).

| contrast | environment | estimate | SE | df | t.ratio | p.value |
|---|---|---|---|---|---|---|
| C×C − C×R | C | −10.535 | 3.898 | 99.207 | −2.703 | 0.0485 |
| C×C − R×C | C | 6.858 | 3.699 | 99.551 | 1.854 | 0.4 |
| C×C − R×R | C | −0.330 | 3.699 | 99.551 | −0.089 | 1 |
| C×R − R×C | C | 17.394 | 3.804 | 100.294 | 4.573 | $<$0.0001 |
| C×R − R×R | C | 10.205 | 3.804 | 100.294 | 2.683 | 0.0512 |
| R×C − R×R | C | −7.188 | 3.550 | 99.014 | −2.025 | 0.274 |
| C×C − C×R | R | 44.395 | 3.844 | 99.679 | 11.549 | $<$0.0001 |
| C×C − R×C | R | 52.112 | 3.616 | 99.138 | 14.411 | $<$0.0001 |
| C×C − R×R | R | 61.193 | 3.616 | 99.138 | 16.922 | $<$0.0001 |
| C×R − R×C | R | 7.717 | 3.804 | 100.294 | 2.029 | 0.271 |
| C×R − R×R | R | 16.799 | 3.804 | 100.294 | 4.416 | 0.000152 |
| R×C − R×R | R | 9.081 | 3.550 | 99.014 | 2.558 | 0.0723 |

**Table S7: Genome-wide hierarchical $F$-statistics after selection at F60.** $F_{SG}$: differentiation among pools within groups; $F_{GT}$: differentiation between groups; $F_{ST}$: total differentiation, with 95% block-jackknife CI. Analyses are within generation F60 and stratified by treatment. Groups are defined by their common ancestor in the Comparison column.

| Treatment | Comparison | Pools | $F_{SG}$ [95% CI] | $F_{GT}$ [95% CI] | $F_{ST}$ [95% CI] |
|---|---|---|---|---|---|
| Control | Pop 1 vs Pop 2 | 12 | 0.024 [0.023, 0.025] | 0.004 [0.003, 0.004] | 0.028 [0.027, 0.029] |
| | 1A vs 1B | 6 | 0.023 [0.022, 0.024] | 0.000 [0.000, 0.001] | 0.023 [0.023, 0.024] |
| | 2A vs 2B | 6 | 0.024 [0.023, 0.025] | 0.001 [0.001, 0.002] | 0.025 [0.025, 0.026] |
| Rotenone | Pop 1 vs Pop 2 | 12 | 0.046 [0.040, 0.051] | 0.014 [0.009, 0.019] | 0.059 [0.051, 0.068] |
| | 1A vs 1B | 6 | 0.045 [0.040, 0.051] | 0.001 [−0.001, 0.004] | 0.046 [0.041, 0.053] |
| | 2A vs 2B | 6 | 0.047 [0.039, 0.056] | −0.004 [−0.007, −0.001] | 0.044 [0.038, 0.050] |

**Table S8: Three-way Jaccard similarity of DEG sets across populations.** Contrasts are between different experimental conditions: control-evolved populations on the control assay environment (C.C), control-evolved populations on the rotenone assay environment (C.R), rotenone-evolved populations on the control assay environment (R.C), and rotenone-evolved populations on the rotenone assay environment (R.R). Overlaps are given for all genes and the subset of genes that overlaps regions with allele frequency changes (cluster genes). The DEG counts for each population lineage (1A3, 2A2, 2A3) sampled are given along with their intersection, union, and Jaccard overlap $J$. The cluster perm. test gives the $p$-value for a permutation test that tests if the number of cluster genes overlapping regions with allele frequency is greater than expected from random.

| Contrast | Subset | 1A3 | 2A2 | 2A3 | Intersection | Union | Jaccard |
|---|---|---|---|---|---|---|---|
| C.C v C.R | all genes | 8265 | 7331 | 8599 | 5829 | 10344 | 0.564 |
| C.C v C.R | cluster genes | 1438 | 1254 | 1511 | 977 | 1840 | 0.531 |
| C.C v R.R | all genes | 173 | 85 | 168 | 21 | 357 | 0.059 |
| C.C v R.R | cluster genes | 46 | 17 | 53 | 8 | 95 | 0.084 |
| C.C v R.C | all genes | 104 | 50 | 76 | 20 | 175 | 0.114 |
| C.C v R.C | cluster genes | 36 | 14 | 27 | 6 | 61 | 0.098 |

**Table S9:** Permutation tests (10,000 permutations) for enrichment of differentially expressed genes (FDR $<$ 0.05) in each candidate cluster. Expected = mean number of cluster genes among random draws of the same number of genes from all genes tested in that contrast; p is one-sided; p (BH) is Benjamini–Hochberg adjusted across all contrast $\times$ cluster tests, with the all-cluster tests adjusted as a separate family. * p (BH) $<$ 0.05.

| Region (Mb) | Genes in cluster | DEGs in cluster | Expected | Fold enrichment | p | p (BH) |
|---|---|---|---|---|---|---|
| **1A3 C.C v C.R (8265 DEGs / 16304 genes)** | | | | | | |
| 2L:16.72–20.12 | 395 | 205 | 200.43 | 1.02 | 0.336 | 0.695 |
| 2L:20.56–23.17 | 358 | 123 | 181.48 | 0.68 | 1.00 | 1.00 |
| 2R:3.92–7.59 | 687 | 191 | 348.24 | 0.55 | 1.00 | 1.00 |
| 2R:9.55–12.91* | 516 | 291 | 261.51 | 1.11 | 0.00460 | 0.0442 |
| 2R:13.46–16.03 | 344 | 185 | 174.36 | 1.06 | 0.136 | 0.480 |
| 3R:7.33–9.44 | 292 | 149 | 148.21 | 1.01 | 0.481 | 0.905 |
| 3R:18.96–20.39 | 149 | 77 | 75.57 | 1.02 | 0.439 | 0.849 |
| 3R:20.57–23.65 | 388 | 217 | 196.82 | 1.10 | 0.0227 | 0.168 |
| All clusters | 3129 | 1438 | 1586.62 | 0.91 | 1.00 | 1.00 |
| **2A2 C.C v C.R (7331 DEGs / 15500 genes)** | | | | | | |
| 2L:16.72–20.12 | 374 | 177 | 177.00 | 1.00 | 0.519 | 0.923 |
| 2L:20.56–23.17 | 322 | 102 | 152.25 | 0.67 | 1.00 | 1.00 |
| 2R:3.92–7.59 | 622 | 167 | 294.33 | 0.57 | 1.00 | 1.00 |
| 2R:9.55–12.91 | 501 | 246 | 236.90 | 1.04 | 0.215 | 0.575 |
| 2R:13.46–16.03 | 330 | 166 | 156.18 | 1.06 | 0.154 | 0.492 |
| 3R:7.33–9.44 | 281 | 137 | 132.91 | 1.03 | 0.333 | 0.695 |
| 3R:18.96–20.39 | 141 | 66 | 66.61 | 0.99 | 0.574 | 0.930 |
| 3R:20.57–23.65 | 373 | 193 | 176.35 | 1.09 | 0.0424 | 0.226 |
| All clusters | 2944 | 1254 | 1392.53 | 0.90 | 1.00 | 1.00 |
| **2A3 C.C v C.R (8599 DEGs / 16304 genes)** | | | | | | |
| 2L:16.72–20.12 | 395 | 205 | 208.28 | 0.98 | 0.650 | 0.959 |
| 2L:20.56–23.17 | 358 | 132 | 188.98 | 0.70 | 1.00 | 1.00 |
| 2R:3.92–7.59 | 687 | 217 | 362.37 | 0.60 | 1.00 | 1.00 |
| 2R:9.55–12.91* | 516 | 306 | 272.16 | 1.12 | 0.00110 | 0.0132 |
| 2R:13.46–16.03 | 344 | 188 | 181.53 | 1.04 | 0.265 | 0.652 |
| 3R:7.33–9.44 | 292 | 159 | 154.02 | 1.03 | 0.299 | 0.695 |
| 3R:18.96–20.39 | 149 | 84 | 78.52 | 1.07 | 0.204 | 0.565 |
| 3R:20.57–23.65 | 388 | 220 | 204.72 | 1.07 | 0.0660 | 0.288 |
| All clusters | 3129 | 1511 | 1650.60 | 0.92 | 1.00 | 1.00 |
| **1A3 C.C v R.R (173 DEGs / 14295 genes)** | | | | | | |
| 2L:16.72–20.12 | 323 | 2 | 3.91 | 0.51 | 0.901 | 1.00 |
| 2L:20.56–23.17 | 265 | 3 | 3.22 | 0.93 | 0.630 | 0.957 |
| 2R:3.92–7.59 | 501 | 5 | 6.06 | 0.82 | 0.731 | 1.00 |
| 2R:9.55–12.91 | 481 | 8 | 5.80 | 1.38 | 0.229 | 0.594 |
| 2R:13.46–16.03* | 313 | 12 | 3.78 | 3.18 | 0.000700 | 0.0110 |
| 3R:7.33–9.44 | 261 | 5 | 3.15 | 1.59 | 0.206 | 0.565 |
| 3R:18.96–20.39 | 132 | 4 | 1.59 | 2.51 | 0.0802 | 0.335 |
| 3R:20.57–23.65 | 358 | 7 | 4.32 | 1.62 | 0.140 | 0.480 |
| All clusters* | 2634 | 46 | 31.84 | 1.44 | 0.00510 | 0.0102 |
| **2A2 C.C v R.R (85 DEGs / 16705 genes)** | | | | | | |
| 2L:16.72–20.12 | 408 | 0 | 2.06 | 0.00 | 1.00 | 1.00 |
| 2L:20.56–23.17 | 392 | 1 | 1.99 | 0.50 | 0.873 | 1.00 |
| 2R:3.92–7.59 | 723 | 4 | 3.70 | 1.08 | 0.517 | 0.923 |
| 2R:9.55–12.91 | 522 | 4 | 2.67 | 1.50 | 0.284 | 0.682 |
| 2R:13.46–16.03 | 346 | 5 | 1.75 | 2.86 | 0.0326 | 0.196 |
| 3R:7.33–9.44 | 297 | 0 | 1.49 | 0.00 | 1.00 | 1.00 |
| 3R:18.96–20.39 | 150 | 1 | 0.77 | 1.31 | 0.538 | 0.930 |
| 3R:20.57–23.65 | 394 | 2 | 1.99 | 1.01 | 0.596 | 0.930 |
| All clusters | 3232 | 17 | 16.41 | 1.04 | 0.481 | 0.641 |
| **2A3 C.C v R.R (168 DEGs / 13896 genes)** | | | | | | |
| 2L:16.72–20.12 | 319 | 5 | 3.85 | 1.30 | 0.340 | 0.695 |

**Table S9:** Permutation tests (10,000 permutations) for enrichment of differentially expressed genes (FDR $<$ 0.05) in each candidate cluster. Expected = mean number of cluster genes among random draws of the same number of genes from all genes tested in that contrast; p is one-sided; p (BH) is Benjamini–Hochberg adjusted across all contrast $\times$ cluster tests, with the all-cluster tests adjusted as a separate family. * p (BH) $<$ 0.05. *(continued)*

| Region (Mb) | Genes in cluster | DEGs in cluster | Expected | Fold enrichment | p | p (BH) |
|---|---:|---:|---:|---:|---:|---:|
| 2L:20.56–23.17 | 245 | 3 | 2.98 | 1.01 | 0.579 | 0.930 |
| 2R:3.92–7.59 | 469 | 7 | 5.66 | 1.24 | 0.335 | 0.695 |
| 2R:9.55–12.91* | 470 | 17 | 5.70 | 2.98 | 1.00e-04 | 0.00240 |
| 2R:13.46–16.03 | 309 | 5 | 3.70 | 1.35 | 0.307 | 0.695 |
| 3R:7.33–9.44 | 256 | 3 | 3.11 | 0.97 | 0.600 | 0.930 |
| 3R:18.96–20.39 | 130 | 0 | 1.57 | 0.00 | 1.00 | 1.00 |
| 3R:20.57–23.65* | 351 | 13 | 4.23 | 3.07 | 0.000500 | 0.00960 |
| All clusters* | 2549 | 53 | 30.80 | 1.72 | 1.00e-04 | 0.000600 |
| **1A3 C.C v R.C (104 DEGs / 13896 genes)** | | | | | | |
| 2L:16.72–20.12 | 319 | 1 | 2.40 | 0.42 | 0.912 | 1.00 |
| 2L:20.56–23.17 | 245 | 1 | 1.84 | 0.54 | 0.841 | 1.00 |
| 2R:3.92–7.59 | 469 | 6 | 3.52 | 1.70 | 0.140 | 0.480 |
| 2R:9.55–12.91 | 470 | 7 | 3.51 | 2.00 | 0.0635 | 0.288 |
| 2R:13.46–16.03* | 309 | 13 | 2.33 | 5.59 | 1.00e-04 | 0.00240 |
| 3R:7.33–9.44 | 256 | 4 | 1.88 | 2.12 | 0.119 | 0.477 |
| 3R:18.96–20.39 | 130 | 0 | 0.98 | 0.00 | 1.00 | 1.00 |
| 3R:20.57–23.65 | 351 | 4 | 2.62 | 1.53 | 0.265 | 0.652 |
| All clusters* | 2549 | 36 | 19.08 | 1.89 | 1.00e-04 | 0.000600 |
| **2A2 C.C v R.C (50 DEGs / 18313 genes)** | | | | | | |
| 2L:16.72–20.12 | 453 | 0 | 1.24 | 0.00 | 1.00 | 1.00 |
| 2L:20.56–23.17 | 475 | 0 | 1.29 | 0.00 | 1.00 | 1.00 |
| 2R:3.92–7.59 | 890 | 3 | 2.44 | 1.23 | 0.442 | 0.849 |
| 2R:9.55–12.91 | 568 | 3 | 1.54 | 1.95 | 0.202 | 0.565 |
| 2R:13.46–16.03* | 359 | 5 | 0.96 | 5.19 | 0.00290 | 0.0309 |
| 3R:7.33–9.44 | 322 | 1 | 0.87 | 1.15 | 0.586 | 0.930 |
| 3R:18.96–20.39 | 162 | 1 | 0.44 | 2.25 | 0.359 | 0.719 |
| 3R:20.57–23.65 | 421 | 1 | 1.14 | 0.88 | 0.686 | 0.985 |
| All clusters | 3650 | 14 | 9.92 | 1.41 | 0.108 | 0.163 |
| **2A3 C.C v R.C (76 DEGs / 14295 genes)** | | | | | | |
| 2L:16.72–20.12 | 323 | 2 | 1.72 | 1.16 | 0.519 | 0.923 |
| 2L:20.56–23.17 | 265 | 3 | 1.38 | 2.17 | 0.161 | 0.498 |
| 2R:3.92–7.59 | 501 | 5 | 2.66 | 1.88 | 0.134 | 0.480 |
| 2R:9.55–12.91 | 481 | 7 | 2.54 | 2.75 | 0.0111 | 0.0969 |
| 2R:13.46–16.03 | 313 | 5 | 1.69 | 2.96 | 0.0268 | 0.178 |
| 3R:7.33–9.44 | 261 | 0 | 1.39 | 0.00 | 1.00 | 1.00 |
| 3R:18.96–20.39 | 132 | 0 | 0.70 | 0.00 | 1.00 | 1.00 |
| 3R:20.57–23.65 | 358 | 5 | 1.91 | 2.61 | 0.0419 | 0.226 |
| All clusters* | 2634 | 27 | 14.00 | 1.93 | 0.000500 | 0.00150 |
| **2A2 R.R v 2A3 R.R (89 DEGs / 13494 genes)** | | | | | | |
| 2L:16.72–20.12 | 310 | 3 | 2.04 | 1.47 | 0.338 | 0.695 |
| 2L:20.56–23.17 | 225 | 1 | 1.48 | 0.67 | 0.781 | 1.00 |
| 2R:3.92–7.59 | 428 | 0 | 2.84 | 0.00 | 1.00 | 1.00 |
| 2R:9.55–12.91 | 463 | 5 | 3.09 | 1.62 | 0.195 | 0.565 |
| 2R:13.46–16.03 | 303 | 5 | 1.98 | 2.52 | 0.0488 | 0.247 |
| 3R:7.33–9.44 | 247 | 1 | 1.62 | 0.62 | 0.809 | 1.00 |
| 3R:18.96–20.39 | 128 | 3 | 0.84 | 3.57 | 0.0538 | 0.258 |
| 3R:20.57–23.65* | 343 | 9 | 2.26 | 3.98 | 0.000800 | 0.0110 |
| All clusters* | 2447 | 27 | 16.15 | 1.67 | 0.00380 | 0.00912 |
| **2A2 R.R v 1A3 R.R (72 DEGs / 13093 genes)** | | | | | | |
| 2L:16.72–20.12 | 297 | 1 | 1.63 | 0.61 | 0.812 | 1.00 |
| 2L:20.56–23.17 | 212 | 1 | 1.17 | 0.85 | 0.687 | 0.985 |
| 2R:3.92–7.59 | 399 | 1 | 2.19 | 0.46 | 0.893 | 1.00 |

**Table S9:** Permutation tests (10,000 permutations) for enrichment of differentially expressed genes (FDR $<$ 0.05) in each candidate cluster. Expected = mean number of cluster genes among random draws of the same number of genes from all genes tested in that contrast; p is one-sided; p (BH) is Benjamini–Hochberg adjusted across all contrast $\times$ cluster tests, with the all-cluster tests adjusted as a separate family. * p (BH) $< 0.05$. *(continued)*

| Region (Mb) | Genes in cluster | DEGs in cluster | Expected | Fold enrichment | p | p (BH) |
|---|---:|---:|---:|---:|---:|---:|
| 2R:9.55–12.91 | 450 | 2 | 2.49 | 0.80 | 0.718 | 1.00 |
| 2R:13.46–16.03* | 295 | 9 | 1.63 | 5.53 | 1.00e-04 | 0.00240 |
| 3R:7.33–9.44 | 241 | 0 | 1.32 | 0.00 | 1.00 | 1.00 |
| 3R:18.96–20.39 | 125 | 2 | 0.70 | 2.87 | 0.153 | 0.492 |
| 3R:20.57–23.65 | 340 | 2 | 1.86 | 1.08 | 0.557 | 0.930 |
| All clusters | 2359 | 18 | 12.98 | 1.39 | 0.0851 | 0.146 |
| **2A3 R.R v 1A3 R.R (47 DEGs / 15902 genes)** | | | | | | |
| 2L:16.72–20.12 | 385 | 4 | 1.15 | 3.48 | 0.0278 | 0.178 |
| 2L:20.56–23.17 | 344 | 1 | 1.01 | 0.99 | 0.638 | 0.957 |
| 2R:3.92–7.59 | 648 | 2 | 1.91 | 1.05 | 0.577 | 0.930 |
| 2R:9.55–12.91 | 510 | 5 | 1.52 | 3.30 | 0.0184 | 0.147 |
| 2R:13.46–16.03 | 337 | 0 | 1.01 | 0.00 | 1.00 | 1.00 |
| 3R:7.33–9.44 | 288 | 0 | 0.85 | 0.00 | 1.00 | 1.00 |
| 3R:18.96–20.39 | 145 | 0 | 0.42 | 0.00 | 1.00 | 1.00 |
| 3R:20.57–23.65* | 381 | 7 | 1.12 | 6.26 | 1.00e-04 | 0.00240 |
| All clusters* | 3038 | 19 | 8.99 | 2.11 | 0.000200 | 0.000800 |

**Table S10: Presence of common chromosomal inversions among founder lines.** For each founder line (mitochondrial donor with its associated nuclear background, or nuclear-only genotype), inversion status is given for five common *Drosophila melanogaster* chromosomal inversions: In(2R)NS, In(3R)K, In(3R)Mo, In(3R)P, and In(3R)C. A value of 1 indicates the inversion is present, 0 indicates the standard (non-inverted) arrangement, and – indicates inversion status was not determined. Statuses were obtained from the Drosophila Genome Nexus [53].

| Founder | In(2R)NS | In(3R)K | In(3R)Mo | In(3R)P | In(3R)C |
|---|---:|---:|---:|---:|---:|
| Bei04 | 0 | 0 | 0 | 0 | 0 |
| Bei05 | 0 | 0 | 0 | 1 | 0 |
| Bei11 | 0 | 0 | 0 | 0 | 0 |
| Bei12 | 0 | 0 | 0 | 0 | 0 |
| Bei23 | 0 | 0 | 0 | 1 | 0 |
| Bei38 | 0 | 0 | 0 | 0 | 0 |
| Bei42 | 0 | 0 | 0 | 1 | 0 |
| Bei52 | 0 | 0 | 0 | 0 | 0 |
| Bei54 | 0 | 0 | 0 | 0 | 0 |
| Bei59 | 0 | 0 | 0 | 0 | 0 |
| ZH23 | 0 | 0 | 1 | 0 | 0 |
| ZH26 | 0 | 1 | 0 | 1 | 0 |
| ZH33 | 0 | 1 | 0 | 0 | 0 |
| ZH42 | 0 | 0 | 0 | 1 | 0 |
| ZW09 | 0 | 0 | 0 | 1 | 0 |
| ZW133 | – | – | – | – | – |
| ZW140 | 0 | 0 | 0 | 1 | 0 |
| ZW142 | 0 | 0 | 0 | 1 | 0 |
| ZW144 | 0 | 0 | 0 | 1 | 0 |
| OreR | – | – | – | – | – |
| DGRP375 | 0 | 0 | 0 | 0 | 0 |
| $w^{1118}$ | – | – | – | – | – |

**Table S11: All F1 founder parental genotypes in the base population.** Female (♀) donor mitochondrial (mito) genotypes are given along with the nuclear background they were carried on. Each of the female donors was crossed to each of two male (♂) nuclear genotypes (OreR/DGRP375) to create a total of 44 F1 founder lines.

| ♀ Mito Genotype | ♀ Nuclear Genotype | ♂ Nuclear Genotype | Source |
| --- | --- | --- | --- |
| Bei04 | Bei04 | OreR/DGRP375 | [58] |
| Bei05 | Bei05 | OreR/DGRP375 | [58] |
| Bei11 | Bei11 | OreR/DGRP375 | [58] |
| Bei12 | Bei12 | OreR/DGRP375 | [58] |
| Bei23 | Bei23 | OreR/DGRP375 | [58] |
| Bei38 | Bei38 | OreR/DGRP375 | [58] |
| Bei42 | Bei42 | OreR/DGRP375 | [58] |
| Bei52 | Bei52 | OreR/DGRP375 | [58] |
| Bei54 | Bei54 | OreR/DGRP375 | [58] |
| Bei59 | Bei59 | OreR/DGRP375 | [58] |
| ZH23 | ZH23 | OreR/DGRP375 | [58] |
| ZH26 | ZH26 | OreR/DGRP375 | [58] |
| ZH33 | ZH33 | OreR/DGRP375 | [58] |
| ZH42 | ZH42 | OreR/DGRP375 | [58] |
| ZW09 | ZW09 | OreR/DGRP375 | [58] |
| ZW133 | ZW133 | OreR/DGRP375 | [58] |
| ZW140 | ZW140 | OreR/DGRP375 | [58] |
| ZW142 | ZW142 | OreR/DGRP375 | [58] |
| ZW144 | ZW144 | OreR/DGRP375 | [58] |
| Zim53 | $w^{1118}$ | OreR/DGRP375 | [59, 60] |
| *D. simulans* sil | $w^{1118}$ | OreR/DGRP375 | [59, 60] |
| *D. yakuba* | $w^{1118}$ | OreR/DGRP375 | [61, 62] |
